# Composition over richness: contrasting top-down and bottom-up effects on lake eukaryotic communities

**DOI:** 10.64898/2026.12.16.774530

**Authors:** Julie M. Guenat, Gérard Lacroix, Molly Baur, Céline Stoffel, Nadège Remollino, Stéphane Paolillo, Simon Agostini, Beatriz Decencière, Alexis Millot, Carine Puppo, Sarah Fiorini, Gianalberto Losapio, Luca Fumagalli

**Affiliations:** Laboratory for Conservation Biology, Department of Ecology and Evolution, University of Lausanne, Lausanne, Switzerland; Sorbonne Université, UPEC, Université Paris Cité, CNRS, INRAE, IRD, Institut d’Écologie et des Sciences de l’Environnement—Paris, iEES-Paris, Paris, France; CNRS, ENS, Centre de Recherche en Écologie Expérimentale et Prédictive & Ecotron Ile-de-France, CEREEP—Ecotron IDF, Saint-Pierre-lès-Nemours, France; Department of Biosciences, University of Milan, Milan, Italy; Swiss Human Institute of Forensic Taphonomy, University Centre of Legal Medicine Lausanne-Geneva, Lausanne University Hospital and University of Lausanne, Lausanne, Switzerland

**Keywords:** environmental DNA (eDNA), eukaryotic communities, lake ecosystems, community composition (β-diversity), taxonomic richness (α-diversity), top-down and bottom-up effects

## Abstract

Top-down and bottom-up mechanisms shape biodiversity, yet their joint effects remain elusive due to limited multitrophic assessments in ecologically realistic experiments. We implemented a fully factorial experiment crossing top-predator introduction (perch *Perca fluviatilis*) with nutrient addition in lake ecosystems and monitored eukaryotic community richness and composition monthly using eDNA over 12 months. Top-predator absence tended to alter genus composition, whereas nutrient addition and their statistical interaction had little effect. Richness was more strongly associated with seasonal variation than with treatments. The genera most associated with each treatment combination spanned all trophic groups, from primary producers to secondary consumers and decomposers, such as the primary consumer *Collodictyon* with lakes with top-predators and without nutrient addition, the green alga *Wislouchiella* with lakes with top-predators and nutrient addition, the predatory flagellate *Katablepharis* with lakes without top-predators or nutrient addition, and the predatory ciliate *Arcuospathidium* with lakes without top-predators and with nutrient addition. Our results show that top-predator loss might restructure lake eukaryotic communities, mostly driven by shifts in protists and small metazoan diversity. Monitoring top-down and bottom-up effects across eukaryotic communities over time is needed for understanding how several facets of biodiversity respond to multiple stressors at once.

## Introduction

Biodiversity is declining at an unprecedented rate (Habibullah et al. 2022, Jaureguiberry et al. 2022), raising concerns due to its key role in sustaining ecosystem functioning and services (Cardinale et al. 2012, Johnson et al. 2017, Díaz et al. 2019). Alteration of natural habitats and modification of natural energy flows in ecosystems, including human-induced top-predator loss and nutrient enrichment from agricultural runoffs, are among the main causes of current biodiversity decline across diverse ecosystem types (Newbold et al. 2015, Cardinale et al. 2019, Su et al. 2021b, Sandor et al. 2022). Yet, attributing biodiversity change to single drivers, and understanding how these drivers combine, remains a challenge in ecology.

Freshwater ecosystems are facing increasing pressure with highly disturbed energy flows (Dudgeon et al. 2006, Carpenter et al. 2011, Yang et al. 2022, Yi et al. 2023, de Guzman et al. 2024, Wang et al. 2025). Ecosystem energy flows are controlled by two main mechanisms: “top-down”, driven by predation from top-predators downwards to prey and primary producers; and “bottom-up”, driven by resources availability from primary producers upward to primary consumers and their predators (Hairston et al. 1960, Wilkinson and Sherratt 2016). For instance, in lakes, the removal of piscivorous fish releases planktivorous fish, which deplete large zooplankton and thereby relax grazing on phytoplankton, a trophic cascade that underpins lake biomanipulation (Carpenter et al. 1985, Su et al. 2021a). Conversely, nutrient enrichment from agricultural runoff stimulates algal growth and leads to eutrophication, ultimately destabilizing lower trophic levels (Smith et al. 1999, Feng et al. 2024). Both of these processes cause shifts in species composition and a decline in biodiversity (Ansari et al. 2011, Dubey and Dutta 2020, Devlin and Brodie 2023). However, there is ongoing debate over whether top-down or bottom-up effects have a greater impact on shaping biological communities (Power 1992, Wilkinson and Sherratt 2016, Belovsky and Slade 2024), though it is established that both mechanisms interact in complex ways (Greenville et al. 2014, Lynam et al. 2017).

How top-down and bottom-up mechanisms affect biodiversity depends on which facet of biodiversity is measured. Most assessments rely on local taxonomic richness (α-diversity), yet richness frequently remains stable even when community composition changes profoundly, because local losses of taxa are offset by gains of others (Dornelas et al. 2014, Hillebrand et al. 2018). Compositional measures are therefore needed to detect biodiversity change. β-diversity captures two distinct facets of compositional change (Anderson et al. 2011): turnover in composition between environmental conditions, and the variability in composition among communities exposed to the same conditions, hereafter community heterogeneity, which is often linked to greater ecosystem stability and resilience (Collins et al. 2018). This stabilizing role is increasingly undermined by biotic homogenization, where species invasions and extinctions reduce ecological distinctiveness across landscapes (Olden 2006). Understanding how top-down and bottom-up mechanisms shape the different facets of biodiversity is key to predicting ecosystem responses under multiple stressors.

Decades of research have investigated how top-down and bottom-up effects shape biodiversity, including species richness and community composition, using laboratory and mesocosm experiments that offer controlled environments to isolate specific ecological drivers. For instance, these experiments have consistently shown that predator loss can reduce community heterogeneity and stability by allowing dominant prey species to proliferate, leading to biotic homogenization and altered trophic dynamics (West et al. 2009, Velthuis et al. 2017, Ross et al. 2021). In parallel, nutrient enrichment has produced variable outcomes: while it can increase heterogeneity and promote stochastic assembly in some communities (Bini et al. 2014, Dittrich et al. 2023), it often reduces diversity among primary producers and consumers through competitive exclusion and species sorting that favours tolerant taxa (White et al. 2018), with these effects being further modulated by consumer species richness in a nutrient-dependent manner (Groendahl and Fink 2017). Nevertheless, these studies often focus only on interactions between few trophic levels and therefore involve a limited number of taxa, while effects on diversity across multiple trophic levels are less explored (Brose and Hillebrand 2016). How top-down and bottom-up mechanisms reshape whole, naturally assembled communities spanning multiple trophic levels therefore remains poorly understood. Furthermore, results from small mesocosm and laboratory experiments are difficult to transfer to natural environments (Sagarin et al. 2016, Wiersma 2022). Two advances now make it possible to address these limitations. First, large experimental lake platforms allow fully factorial and replicated manipulations of top-predators and nutrients in ecosystems that reproduce the morphology and complexity of natural lakes. Second, environmental DNA (eDNA) metabarcoding monitoring, a high-throughput approach that detects genetic material organisms shed into the environment (e.g., from living and dead cells, faeces, gametes) and is extracted from environmental samples (e.g., water, soil), now enables the simultaneous detection of a broad range of taxa (Taberlet et al. 2018).

Here, we combined both approaches in twelve experimental lakes, using a fully factorial design crossing top-predator presence (perch, *Perca fluviatilis*, preying on roach, *Rutilus rutilus*) and nutrient addition, and monitored eukaryotic communities monthly by eDNA metabarcoding. We addressed four questions. (i) Do top-predator absence and nutrient addition alter the genus composition of eukaryotic communities? We expected nutrient addition to shift community composition, whereas top-predator absence may have more subtle effects mediated by trophic cascades. (ii) Which genera, and which trophic groups, characterize each treatment combination? This question was addressed descriptively, to identify the taxa underlying compositional changes. (iii) Do top-predator absence and nutrient addition affect community heterogeneity? We expected their combined influence to homogenize communities, i.e. to reduce within-treatment dissimilarity. (iv) Do top-predator absence and nutrient addition affect taxonomic richness (α-diversity)? We expected both factors to reduce richness, with a non-additive interaction between them.

## Material and Methods

### Sampling site

To assess the individual and combined effects of top-down and bottom-up effects on lake eukaryotic biodiversity, we conducted a field experiment at the experimental lake platform of the CNRS-ENS research station in Nemours, France (see Supporting information for details).

The experiment took place in 12 artificial lakes (15 × 30 m), that replicate natural lake ecosystems, with a littoral zone composed of 20 cm of arable soil followed by a pelagic zone with a 45° slope which reaches the bottom of the lake at a depth of 3 m. These lakes have been naturally colonized by local taxa since their creation in 2013–2014. In January 2022, all lakes were emptied and refilled with homogenized reservoir water to standardize initial conditions. Lakes were then assigned to a 2 × 2 factorial design crossing top-predator presence/absence (top-down control) with nutrient addition/no addition (bottom-up control).

In detail, we introduced 42 perch (European perch, *Perca fluviatilis*) into half of the lakes to establish the top-down control (Fig. 1). Although perch undergoes ontogenetic dietary shifts, becoming piscivorous at approximately 110-185 mm total length (Ning et al. 2025), we considered this fish functions as a top-predator in this enclosed ecosystem, where it faces no predation and roach was the sole available fish prey. To verify that the predator manipulation was effective, we surveyed fish communities by trawl netting over seven days in November 2022. Perch were confirmed present in all six top-predator lakes. Roach were less abundant in presence of top-predator, shifted toward larger adults consistent with size-selective predation, and showed near-complete recapture rates reflecting population depletion (Supporting information).

**Figure 1:**
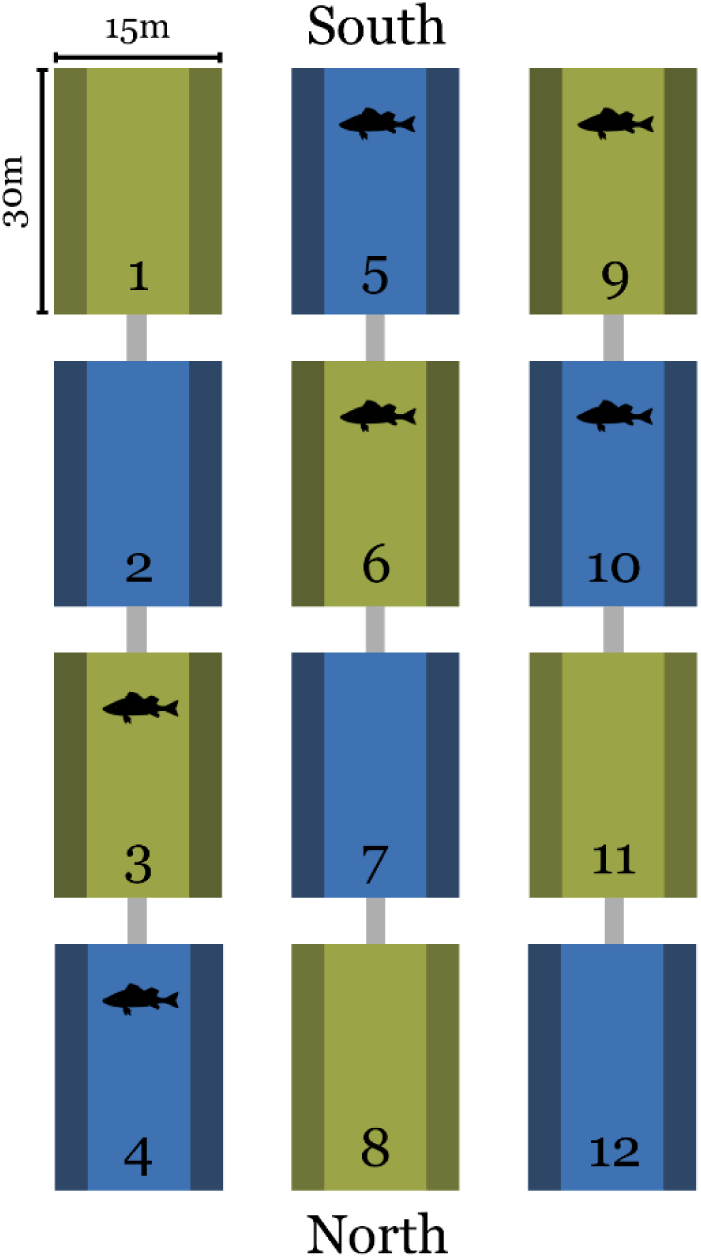
Scheme of the fully factorial design of the Artificial Lake platform at the CEREEP-Ecotron station (Nemours, France). Rectangles correspond to the lakes. Green ones represent lakes under nutrient addition treatment (i.e., two successive additions (on the 23rd of June and the 1st of August 2022) of 147 g phosphorus and 957.2 g nitrogen). Blue ones represent lakes under no nutrient addition treatment. Lakes with fish correspond to lakes with top-predators while empty lakes correspond to lakes without top-predators. Numbers represent the lakes ID.

We added 147 g of phosphorus and 957.2 g of nitrogen per lake to half of the lakes on two occasions (June 23 and August 1, 2022; Fig.1) to establish the bottom-up control. Although nutrients were added mid-season, their effects were considered active from April 2022, due to biannual enrichment in the same lake since their creation, contributing to persistent legacy effects in sediments and organic matter (Niemistö and Lund-Hansen 2019, Hanson et al. 2023). To verify the nutrient manipulation, we assessed contemporaneous water-column chemistry (dissolved PO₄ and DIN) and algal biomass (chlorophyll *a* via BBE fluoroprobe) during the experiment and used a monitoring chlorophyll *a* record spanning 2016–June 2023 (n = 984 measurements) to confirm legacy enrichment. While no instantaneous water-column signal was detected during the experiment, nutrient-treatment lakes had consistently higher algal biomass across all monitored years, confirming a legacy nutrient effect (Supporting information).

Each of the four treatment combinations, i.e. (i) top-predator presence and nutrient unenriched (Pred+/Nutr-), (ii) top-predator absence and nutrient unenriched (Pred-/Nutr-), (iii) top-predator presence and nutrient enriched (Pred+/Nutr+), (iv) top-predator absence and nutrient enriched (Pred-/Nutr+), was replicated three times (Fig. 1).

### Water sampling

We collected water samples using 0.45 µm pore-size filters (Waterra, Calgary, Alberta, Canada) mounted on a capsule holder attached to a 4 m pole. This device was washed with a 10% bleach solution and wiped with cleaning paper before and between sampling at each lake. We connected the capsules to the Argaly filtration system, consisting of a membrane pump connected to a battery (Argaly, St-Hélène-du Lac, France), using a 6.5 m long tube (#9589.1, 6 mm, 8 mm, Rotilabo®) (picture of the sampling setup in Supporting information).

Each month starting April 21, 2022 (Supporting information for sampling dates), we filtered 4 L of water from each of the 12 artificial lakes. To minimize effects of daily variation in eDNA, three to four people (one per lake) sampled the lakes as simultaneously as possible, always in the same order each month to ensure comparability over the year. Because species composition, and thus eDNA, is expected to stratify along the water column (Handley et al. 2019, Littlefair et al. 2021), the 4 L were collected as four 1 L subsamples filtered through the same capsule: at 0.4 m and 1.25 m above the bottom, and at the surface in both the centre and the littoral zone of the lake. Due to high organic matter in the water, filters often clogged, so we opted to filter for 10 min rather than aiming to reach 1 L and controlled the volume filtered using a 1 L clear glass bottle (#10058104, Duran®, Schott). After sampling, air was pumped for an additional minute to empty the capsule of lake water. Then, we filled the capsules with 50 mL of Nucleic Acid Preservation (NAP) Buffer (Camacho-Sanchez et al. 2013) and shook them by hand for approximately 1 min. In addition, at each sampling session, we included a field negative control, by adding 50 mL of NAP buffer to a blank capsule under field conditions, and technical replicates, by sampling one lake in triplicate with three capsules filtering simultaneously (Supporting information). In total, we collected 195 samples over a period of 13 months, including the negative controls and the technical replicates.

### Laboratory procedures

We extracted the DNA from the filters in a room dedicated to low DNA-content sample and pre-PCR setup. Each capsule was shaken for 30 s, rotated 45°, and shaken for another 30 s using a Waterra shaker consisting of a sabre saw modified with a 3D-printed capsule holder (Waterra, Calgary, Alberta, Canada). The NAP buffer in the capsule was transferred to a 50 mL Falcon tube by pushing air through the capsule using a 50 mL Luer Lock syringe with a 3D-printed tip (Waterra, Calgary, Alberta, Canada), with the tip changed between each capsule.

We centrifuged the 50 mL Falcon tube for 1 h at 4 °C at 7,830 rpm to pellet cells, debris, and other particles. Supernatant was discarded and the pellet was resuspended in 700 µL of 1x RNA shield as well as 70 µL of PK digestion buffer from the Quick-DNA/RNA^TM^ Miniprep Plus kit (Zymo Research). We then transferred the 770 µL to a 2 mL nuclease-free tube containing 35 µL of proteinase K and incubated the samples for at least 1 h at 55 °C. We followed the protocol from the Quick-DNA/RNA™ Miniprep Plus kit from the “(III) DNA and RNA Purification” step. We performed the elution in 100 µL of nuclease-free water. While RNA-preserving reagents were used during the extraction process, the present study is restricted to DNA-based analyses; RNA data are planned for subsequent research.

We divided the 195 eDNA samples into four separate PCR plates for amplification using a multiplex of two primer pairs, Euka01 and Euka03 (respectively amplifying the V7 and V9 regions of the 18S rDNA; Taberlet et al., 2018), chosen for their broad taxonomic coverage across eukaryotes to enable an exploratory community-wide approach. PCR mix contained 1x AmpliTaq Gold 360 mix (Applied Biosystem) and 0.2 µM forward and reverse Euka01 and Euka03 primers tagged using dual combinatorial indexing, in a final volume of 20 µL. We used the following thermocycling conditions: denaturation at 95°C for 10 min, followed by 40 cycles of 30 s at 95°C, 30 s at 55°C and 1 min at 72°C, followed by a final elongation step of 7 min at 72°C. Each sample was replicated three times in separate PCR plates, for a total number of twelve PCR plates.

We then proceeded to the library preparation using the TagSteady protocol as described in Carøe & Bohmann (2020). We pooled PCR replicates from the same samples and prepared four separate libraries. Libraries were quantified by qPCR using KAPA Library Quantification Kit (Roche) and their quality was assessed using a fragment analysis before performing a 150 paired-end sequencing on an Illumina Miniseq Sequencing System with a high-Output Kit (Illumina).

### eDNA data processing

We first compiled two reference databases, one for each set of primer, by recovering the whole set of both eukaryotic and prokaryotic DNA sequences (as the primers can amplify both domains) from EMBL-European Nucleotide Archive (release 259, 23 December 2023) and downloading the Taxonomy from NCBI. Then we performed an *in-silico* PCR using eco-PCR software (Ficetola et al. 2010) and retained the sequences matching Euka01 or Euka03 primers with up to three mismatches, resulting in amplicon lengths comprised between 48 bp and 777 bp for Euka01, and 49 bp and 264 bp for Euka03.

The sequence reads were processed using the OBITools software (Version 4, Boyer et al., 2016). We assembled forward and reverse reads using *obipairing* with a minimum identity of 0.8 and minimum overlap of 10 bp. We discarded the unaligned sequences (i.e., annotated as “join”). Sequences were demultiplexed (i.e., assigned to samples) using *obimultiplex* and were then dereplicated using *obiuniq*. To remove PCR errors, *obiclean* was used to retain leading sequences, which are defined as sequences that are not variants of another sequence whose count is higher than 5% of its own. We removed sequences with a count lower than 10 and clustered sequences using the Sumaclust software (Version 1.0.36, Mercier et al., 2013). Taxonomic assignment of the Molecular Operational Taxonomic Units (MOTUs) was performed using *obitag* with the reference databases (Supporting information for fate of reads and unique sequences through OBITools pipeline).

We cleaned the OBITools output using the MetabaR package (Version 1.0.0, Zinger et al., 2021) in R (Version 4.3.3, R core Team & R Foundation for Statistical Computing, 2024). First, to account for potential contamination from laboratory procedures, we removed sequences that had higher read counts in negative controls (i.e., field, extraction, PCR, and sequencing controls) than in experimental samples. Second, we filtered the MOTUs to retain only eukaryotic sequences. Third, to address PCR errors, we assessed sequencing depth and removed PCR plate wells with fewer than 100 attributed reads. Additionally, we evaluated replication consistency by comparing within-replicate and between-replicate variability. Finally, we addressed tag-jumps (i.e., chimeric sequences generated during the sequencing process) by applying a series of thresholds to determine their impact on read proportion. We visualized the effect of these thresholds on read abundance and MOTU richness, and selected an optimal threshold for each library (Supporting information for thresholds values and for the effect of metabaR quality check on reads and MOTUs richness). After sequence cleaning, we aggregated the PCR replicates into a single presence-absence matrix. A MOTU was considered present if it was detected in at least two out of three PCR replicates (detection frequency ≥ 2/3). This conservative criterion reduces false positives by requiring consistent detection across independent PCR amplifications. We then retained a MOTU as present if it met this criterion in at least one of the two markers.

The relative read abundance (i.e., the number of reads of a sequence in a sample divided by the total number of reads of the same sample) per eukaryotic phylum is reported for each marker separately and the number of MOTUs detected per phylum as well as the complementarity between markers are shown in the supporting information.

After contaminant removal, we checked the plausibility of taxa identified through the eDNA approach, as the dataset included DNA from organisms unlikely to occur in freshwater such as Ctenophora, a strictly marine phylum, and exclusively terrestrial taxa. We reviewed all 895 MOTUs using the World Register of Marine Species (WoRMS) and Global Biodiversity Information Facility (GBIF) databases, as well as the literature, to classify each taxon as aquatic, terrestrial, or both. Terrestrial-only and marine-only taxa were removed, leaving 797 MOTUs for subsequent analyses. During this process, we also standardized the taxonomical path in accordance with GBIF nomenclature, acknowledging that while it may not always reflect the most accurate taxonomy, particularly for protists, it provides a consistent framework for cross-taxon comparisons and data standardization.

### Statistical analyses

All analyses were performed in R (Version 4.3.3, R core Team & R Foundation for Statistical Computing, 2024). Prior to statistical analyses, we assessed potential biases related to sequencing depth and filtered water volume. Rarefaction curves showed incomplete saturation (Supporting information), and a moderate positive correlation between read depth and MOTU richness was detected for both EUKA01 and EUKA03 (Supporting information). We did not rarefy the data because all downstream analyses were conducted on presence/absence data, which are less sensitive to read depth variation than abundance data. The volume filtered ranged from 2.38 to 4.5 L (median = 4 L) and was not correlated with read depth (Supporting information).

In all analyses, treatments were coded as two binary factors, top-predator absence and nutrient addition, together with their interaction. The reference level was lakes with top-predators and without nutrient addition, as this combination represents the expected natural ecosystem dynamics. One of the 156 lake × month samples (12 lakes × 13 months) was missing (lake 2 in December 2022). We restricted the analyses to the 12 months in which all 12 lakes were sampled (144 samples), so that every lake contributed the same number of samples.

To address our first question, i.e. whether top-predator absence and nutrient addition altered the taxonomic composition of lake communities, we analysed community composition at the genus level. We performed a Canonical Correspondence Analysis (CCA) (Ter Braak 1987, Jongman et al. 1995) on the presence/absence matrix of genera, with top-predator absence, nutrient addition and their interaction as constraining variables, and collection month as a conditioning variable to remove shared seasonal variation. Because CCA is sensitive to singleton effects (i.e., the disproportionate influence of rare taxa that often represent sampling artifacts or transient taxa) (Jongman et al. 1995), we excluded genera present in 5% or fewer of the samples (retaining 142 of 354 genera). This choice was assessed by repeating the analysis with occurrence thresholds of 0, 1 and 10% (Supporting information).

Significance was assessed with permutation tests (999 permutations) using the anova function of the vegan package (version 2.6-8; Oksanen *et al*. 2024). To account for the non-independence of samples from the same lake over time, we defined each lake as a whole plot comprising its 12 monthly samples and we permuted these whole plots freely among lakes, while samples within a lake were not permuted (permute package; Simpson 2022). Each permutation thus reassigned entire lake time series to treatments, so that treatment effects were tested at the level of the 12 lakes rather than the 144 samples. We first tested whether the treatments jointly explained a significant part of community composition (global test of the full model). We tested the interaction between top-predator absence and nutrient addition as a marginal term in the full interactive model, i.e. its effect after accounting for both main effects. Finally, we tested top-predator absence and nutrient addition as marginal terms in an additive model without the interaction.

To address our second question, i.e. which organisms and trophic groups were most associated with each treatment combination, we computed the centroid of each of the four treatment combinations from the linear combination scores of the samples on the three constrained axes of the CCA described above. We then projected the genus scores onto each centroid, so that a positive score indicates a positive association of the genus with the treatment combination, and a negative score a negative association. For each combination, we retained the three genera with the highest and the three with the lowest scores. As some genera were selected for several combinations, this yielded 19 genera in total. These genera were then assigned to trophic groups (primary producers, mixotrophs, primary consumers, secondary consumers and decomposers) based on the literature and the AquaticWeb database (https://eseweb.rennes.inrae.fr/bdd_predation/).

To address our third question, i.e. whether top-predator absence and nutrient addition affected community heterogeneity, we computed the pairwise Sørensen dissimilarity between lakes of the same treatment combination sampled in the same month, using the vegdist function of the vegan package with the Bray–Curtis index applied to presence/absence data, on the same 142 genera as above. With three lakes per treatment combination, this yielded three pairwise values per treatment combination and month (144 values over the 12 fully sampled months). We analysed dissimilarity with a generalised linear mixed model with a beta distribution and logit link (glmmTMB package; Brooks et al. 2017), with top-predator absence, nutrient addition and their interaction as fixed effects. Since the beta distribution does not allow strict 0 or 1 values, we transformed dissimilarities following Smithson and Verkuilen (2006)(y′ = [y(n − 1) + 0.5]/n), where n is the number of observations. We included the collection month as a random intercept to account for shared temporal variation, and a first-order autoregressive structure was fitted for each lake pair to account for temporal autocorrelation between successive months. Fixed effects were tested with Type II Wald χ² tests (car package; Fox & Weisberg 2019), and the effect of nutrient addition within each predator level was estimated with the emmeans package (Lenth 2019). Model assumptions were checked with simulated residuals (DHARMa package; Hartig 2022).

Finally, to address our fourth question, i.e. how top-down and bottom-up effects influence taxonomic richness, we computed the taxonomic richness as the number of phyla, classes, orders, families, genera and MOTUs detected. We performed, for richness at each taxonomic level, a GLMM with taxonomic richness as response variable fitted with a Poisson distribution (glmmTMB package, version 1.1.9, Brooks et al., 2017), on the same 144 samples as the community analyses. We included the absence of top-predators and the addition of nutrients as explanatory variables, including their interaction. The random structure was defined a priori from the sampling design and kept identical across taxonomic levels: a random intercept for collection month, accounting for the variation shared by all lakes sampled on the same date, and a first-order autoregressive structure for each lake, accounting for repeated measurements and temporal autocorrelation within lakes. We tested the fixed effect with type II Wald χ^2^ tests (car package, Fox and Weisberg 2019) and checked the model validity using the DHARMa package (version 0.4.6, Hartig, 2022).

## Results

First, we investigated how top-down and bottom-up effects influence the taxonomic composition of lake communities. Collection month accounted for 17.6% of the total inertia in genus composition, whereas top-predator absence, nutrient addition and their interaction together accounted for 2.7% of the total inertia (constrained inertia = 0.109; total inertia = 4.037), corresponding to 3.3% of the inertia remaining after removal of the variation explained by collection month (Supporting information). The first and second constrained axes explained 1.3% and 1.2%, respectively, of the variation in genus composition remaining after removal of the variation explained by collection month (Fig. 2, Supporting information). We found that genus composition did not differ among the four treatment combinations (df = 3, F = 1.46, inertia = 0.109, p = 0.256; Supporting information). Top-predator absence was only marginally associated with changes in genus composition (df = 1, F = 1.74, inertia = 0.043, p = 0.064; Supporting information), while nutrient addition was not associated with it (df = 1, F = 1.61, inertia = 0.040, p = 0.141; Supporting information). The interaction between top-predator absence and nutrient addition was not associated with changes in genus composition (Supporting information). Communities were separated by top-predator absence along the first axis and by nutrient addition along the second axis, so that treatment combinations differing in both factors occupied opposite positions in the constrained space (Fig. 2).

**Figure 2:**
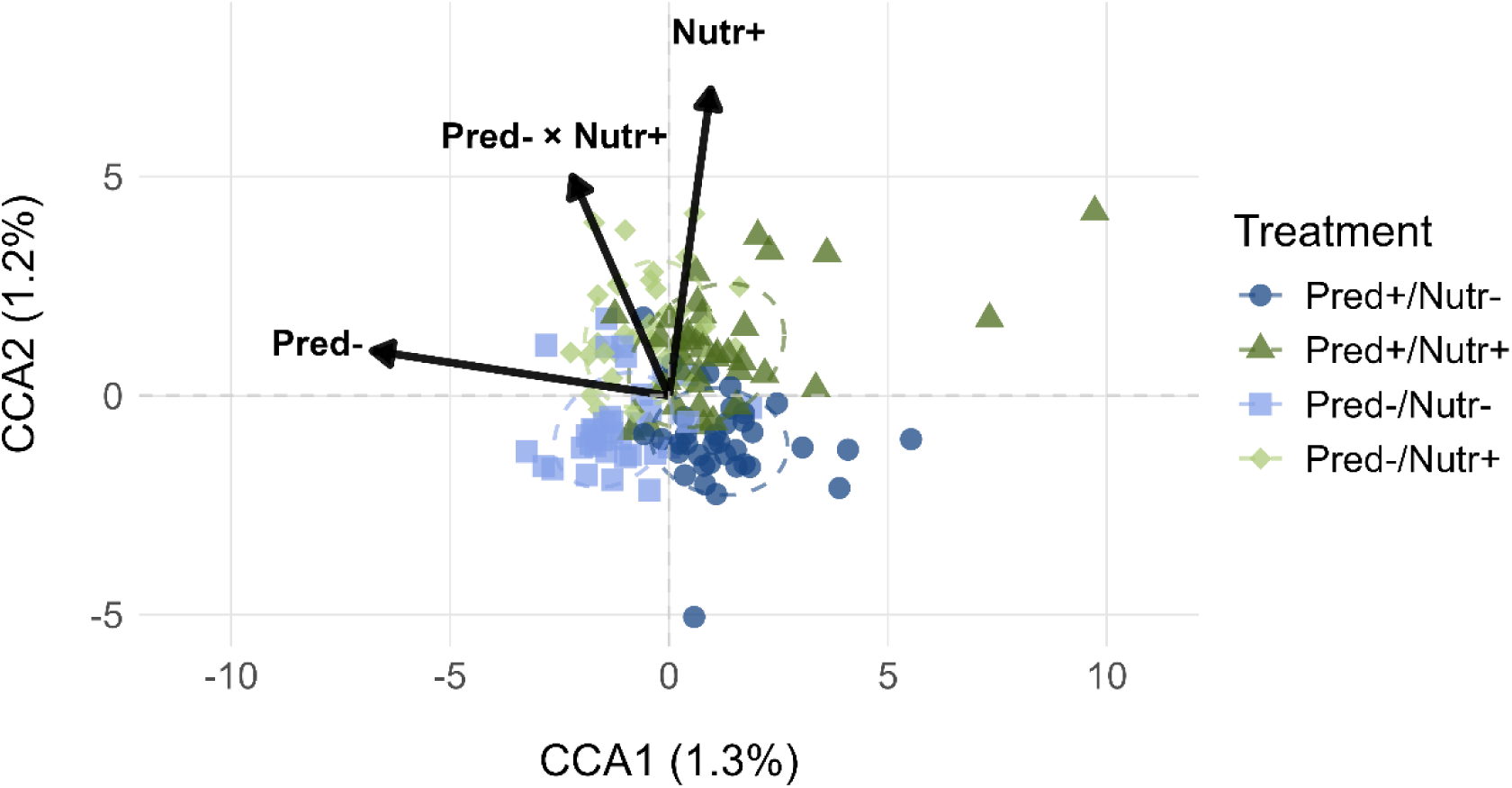
Canonical correspondence analysis (CCA) of eukaryotic genus composition in relation to top-predator absence and nutrient addition treatments. The CCA was performed on genus presence/absence data (142 genera present in more than 5% of samples) from 144 samples, corresponding to 12 lakes sampled during the 12 months in which all lakes were sampled. Collection month was included as a conditioning variable. Points show the sample scores on the first two constrained axes, coloured and shaped by treatment combination. Dashed ellipses are 75% confidence ellipses for each treatment combination, based on a multivariate t-distribution. Arrows show the biplot scores of top-predator absence (Pred-), nutrient addition (Nutr+) and their interaction (Pred-× Nutr+), relative to lakes with predators and without nutrient addition. Axis percentages give the proportion of inertia explained by each axis after removal of the variation explained by collection month.

Secondly, we identified the genera most strongly associated with each treatment combination (Fig. 3, Supporting information). Overall, genera positively associated with treatment combinations with top-predators (Pred+) tended to be negatively associated with the corresponding combinations without top-predators (Pred-), and vice versa, consistent with the separation of treatments along the first constrained axis (Fig. 2). This reversal was strongest for *Collodictyon*, which was among the most positively associated genera in lakes with top-predators and without nutrient addition (Pred+/Nutr-) but among the most negatively associated in lakes without top-predators and with nutrient addition (Pred-/Nutr+). Associations also reversed with nutrient addition: *Wislouchiella* was among the most negatively associated genera in lakes with top-predators and without nutrient addition (Pred+/Nutr-) but among the most positively associated with nutrient addition (Pred+/Nutr+). *Rhynchopus* was among the most positively associated genera in lakes without top-predators and without nutrient addition (Pred-/Nutr-), and among the most negatively associated in lakes with top-predators and with nutrient addition (Pred+/Nutr+) (Fig. 3).

**Figure 3:**
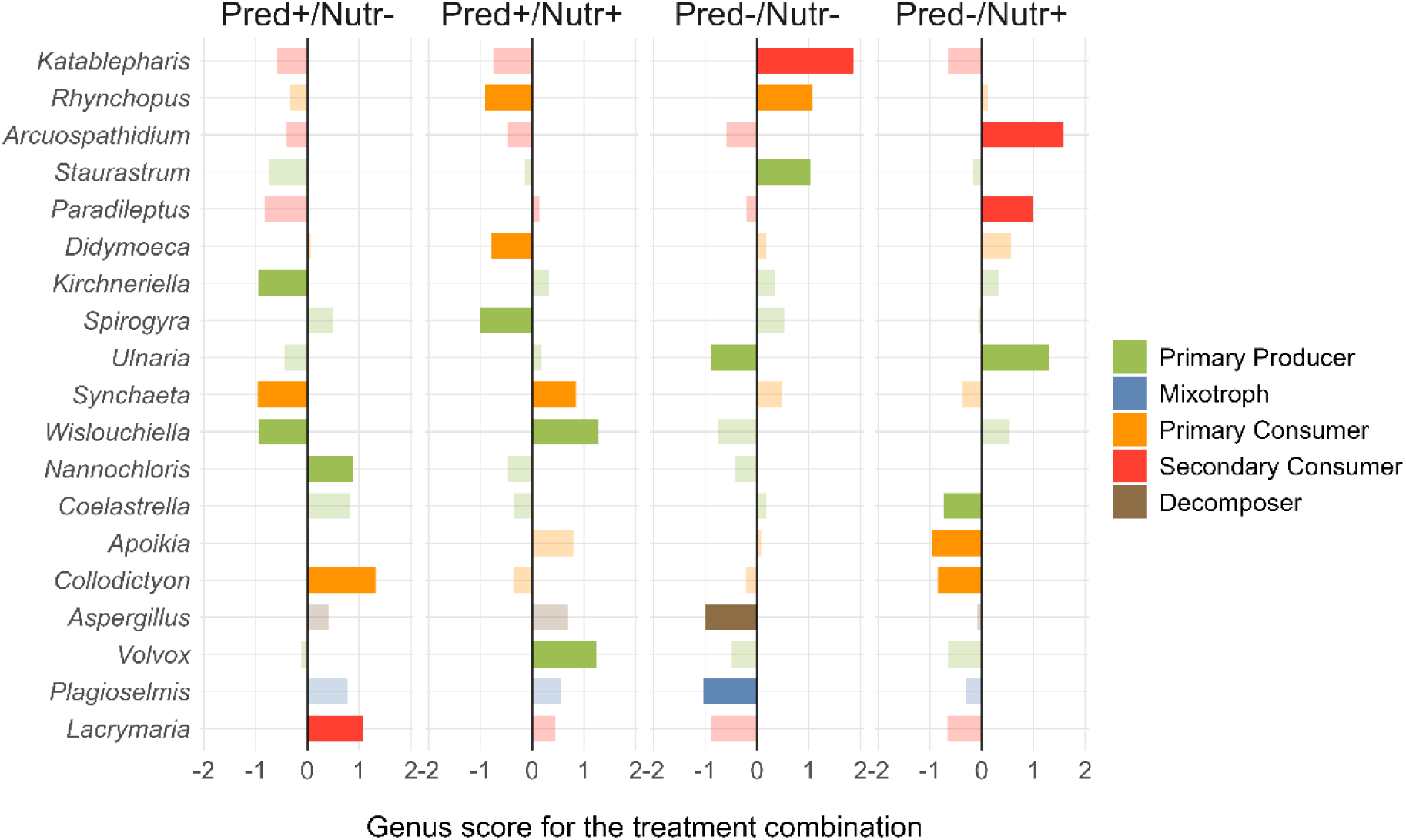
Eukaryotic genera most strongly associated with each treatment combination. Genus scores were derived from the canonical correspondence analysis (CCA) including top-predator absence (Pred-), nutrient addition (Nutr+) and their interaction, conditioned on collection month (144 samples, 142 genera present in more than 5% of samples). For each treatment combination, the score of a genus is the projection of its position onto the centroid of that treatment combination in the space of the three constrained axes. Positive scores indicate a positive association and negative scores a negative association with the treatment combination. In each panel, the three genera with the highest and the three with the lowest scores are shown in full colour; the other genera selected in at least one treatment combination (19 genera in total) are shown in light colour for comparison. Colours indicate trophic groups, assigned from the literature and the AquaticWeb database.

Thirdly, we assessed how top-predator absence and nutrient addition affected within-treatment community heterogeneity. Neither top-predator absence, nutrient addition, nor their interaction were associated with community heterogeneity (Fig. 4, Supporting information).

**Figure 4:**
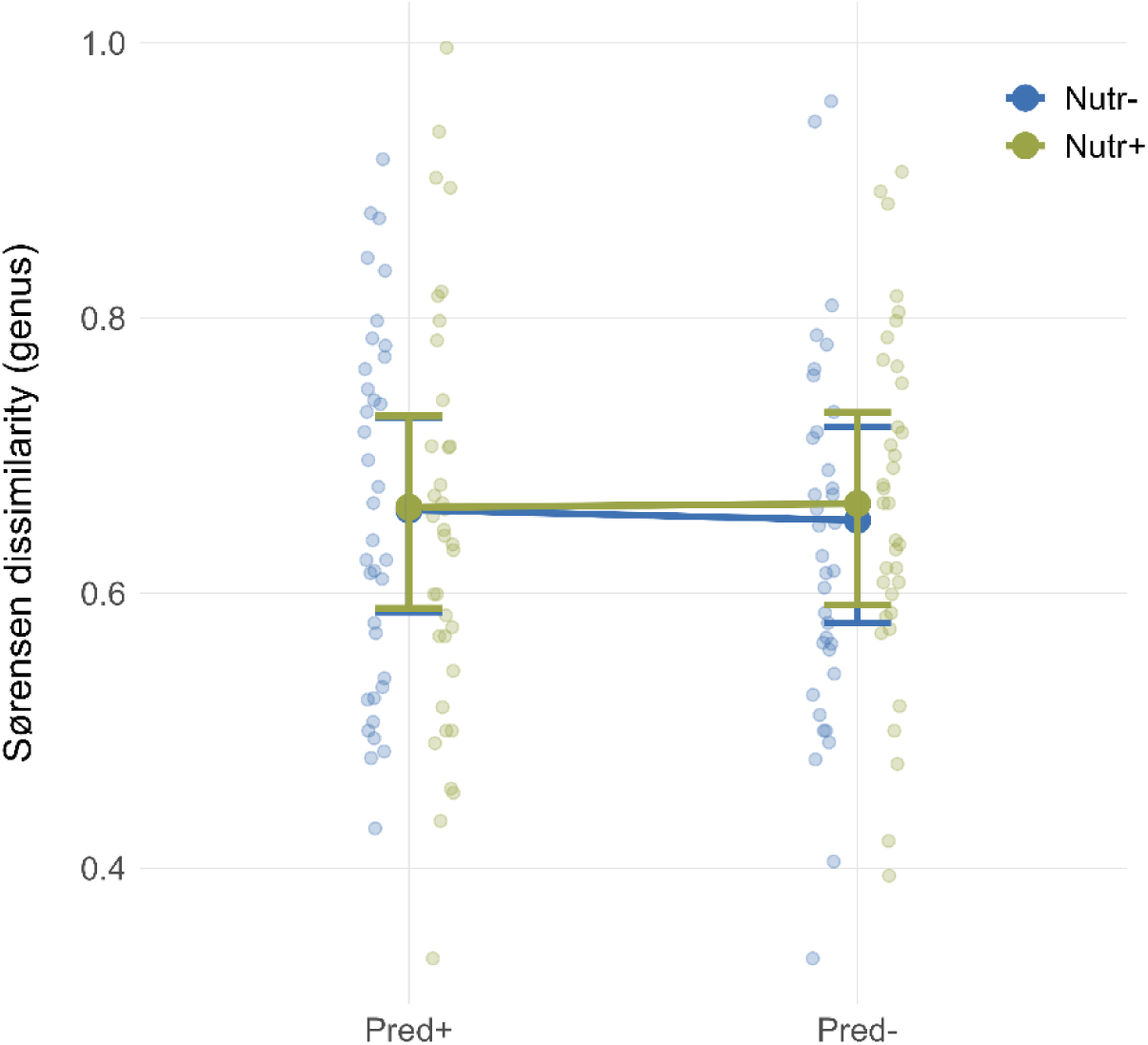
Within-treatment dissimilarity of eukaryotic genus composition. Small points show the pairwise Sørensen dissimilarity between lakes of the same treatment combination sampled in the same month, computed on presence/absence data of the 142 genera present in more than 5% of samples. There are three lake pairs per treatment combination and month over the 12 fully sampled months, giving 36 values per treatment combination and 144 in total. Large points and error bars show the means and 95% confidence intervals estimated by a generalised linear mixed model with a beta distribution. The model included top-predator absence (Pred-), nutrient addition (Nutr+) and their interaction as fixed effects, a random intercept for collection month, and a first-order autoregressive structure for each lake pair. Pred+ and Pred-: lakes with and without predators; Nutr- and Nutr+: lakes without and with nutrient addition.

Finally, we investigated how top-down and bottom-up effects influence taxonomic richness (α-diversity). Taxonomic richness was not associated with top-predator absence, nutrient addition or their interaction at any taxonomic level, from phylum to MOTU (Fig. 5, Supporting information).

**Figure 5:**
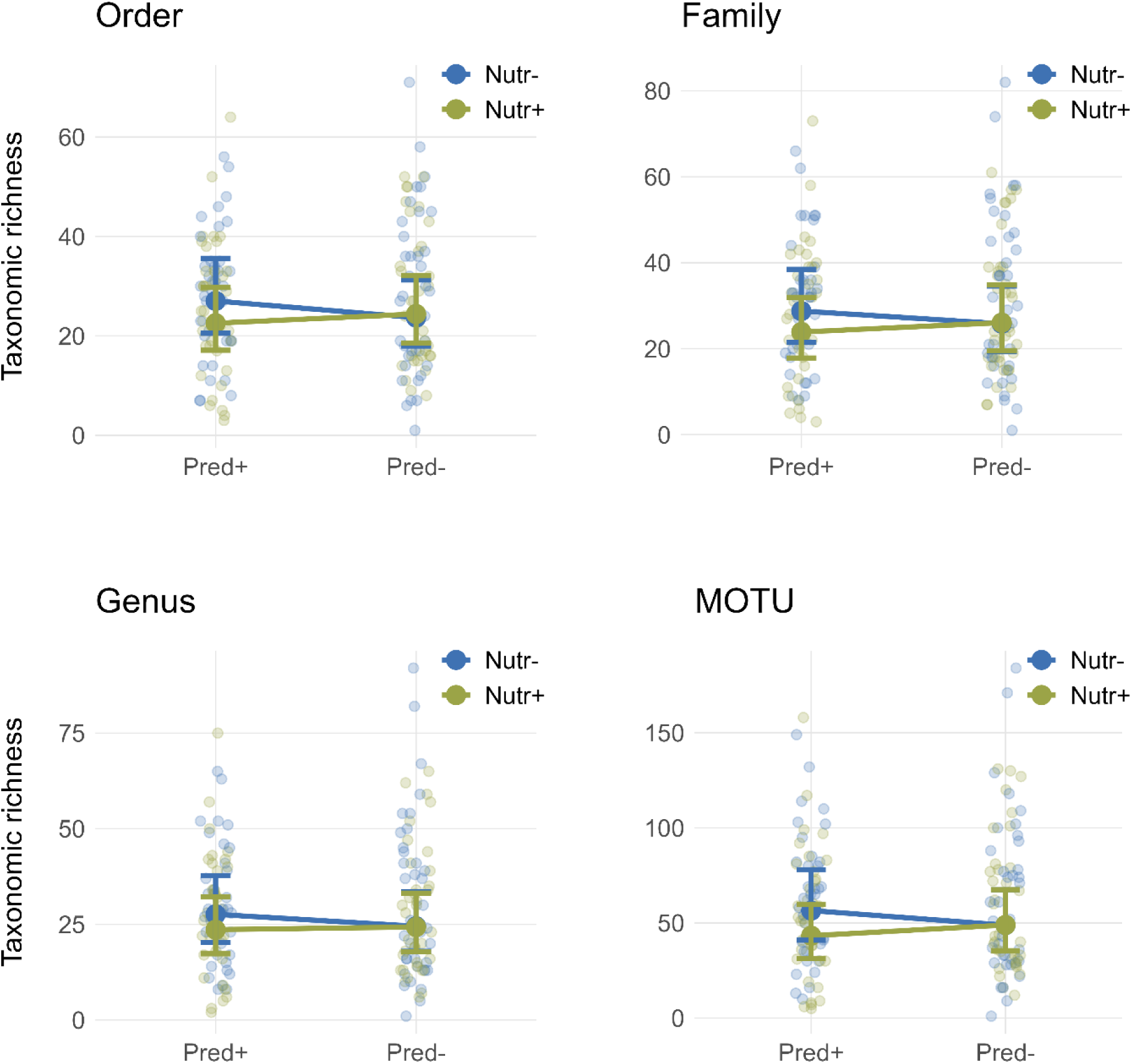
Taxonomic richness of eukaryotic communities in relation to top-predator absence (Pred-), nutrient addition (Nutr+) and their interaction. Richness was measured as the number of orders, families, genera and MOTUs detected per sample. Small points show the observed richness of each sample (144 samples from 12 lakes over the 12 fully sampled months; 36 per treatment combination). Large points and error bars show the means and 95% confidence intervals estimated by generalised linear mixed models with a Poisson distribution, including top-predator absence, nutrient addition and their interaction as fixed effects, a random intercept for collection month, and a first-order autoregressive structure for each lake. Pred+ and Pred-: lakes with and without predators; Nutr- and Nutr+: lakes without and with nutrient addition.

## Discussion

Anthropogenic stressors such as predator removal or nutrient addition alter energy flows and ecosystem stability through top-down and bottom-up mechanisms. There is therefore a critical need to elucidate the interplay of these two mechanisms to be able to mitigate their negative impacts on ecosystems. However, the understanding of their importance and intensity remains debated and difficult to disentangle. In this study, we addressed this knowledge gap by assessing the joint, interactive effects of top-predator removal and nutrient addition over time in a unique setup of experimental lake ecosystems that provide a real-world environmental context.

Our results revealed that genus composition of eukaryotic communities was only marginally associated with top-predator absence and was independent of nutrient addition and its interaction with top-predator absence. Treatment effects were nevertheless modest compared to seasonality as community composition showed a large variation over time.

Finally, community heterogeneity or taxonomic richness were also independent of top-predator absence and nutrient addition. Although we used broad-range eukaryotic markers to capture community-wide diversity, the communities were mainly composed of unicellular eukaryotes and small metazoans. Unicellular organisms are captured as whole cells on filters and yield abundant DNA, whereas larger metazoans release mostly sparse and degraded DNA (Ruppert et al. 2019). Our results therefore primarily describe the responses of the basal, planktonic trophic levels of the food web.

The marginal effect of top-predator absence on genus composition is consistent with the well-established role of top-predators in structuring communities of different ecosystems, from the trophic cascades triggered by the loss of wolves in Yellowstone National Park (Beschta and Ripple 2009) or sea otters in the Western Aleutian Islands (Estes et al. 1978) to experimental and long-term evidence that predators restructure the composition of prey communities in marine systems (Stier et al. 2014, Ellingsen et al. 2015, Amundrud et al. 2015). In lakes, the removal of piscivores releases planktivorous fish, which reduce large zooplankton and thereby relax grazing on phytoplankton (Carpenter et al. 2001, Su et al. 2021a). Our fish survey supports the first step of this trophic cascade: in the presence of perch, roaches were markedly less abundant and dominated by larger individuals (Supporting information). Although perch undergo ontogenetic diet shifts and are piscivorous only above a certain size (Ning et al. 2025), these patterns indicate that perch exerted strong predation on roach in our lakes.

We therefore hypothesise that the higher density of roach in lakes without top-predators propagated through the zooplankton to the protists and algae, as zooplankton are known to regulate the structure of small eukaryote communities (Lepère et al. 2007), and the absence of top-predators has been shown to alter invertebrate (Toro et al. 2020, Kafula et al. 2024) and primary producer communities (Ross et al. 2021, Da et al. 2023). Because our eDNA approach did not provide information on population densities, these mechanisms remain hypotheses that should be tested by monitoring the abundance of key taxa across trophic levels.

Responses to top-down and bottom-up mechanisms are known to be taxon-specific. For instance, it has been shown that cladocerans and copepods, which are closely related groups, decline in the presence of fish whereas rotifers increase and eutrophication amplifies the response of copepods but dampens that of cladocerans and rotifers (Su et al. 2021a). The genera most strongly associated with each treatment combination illustrate how communities were restructured in response to top-predator removal and nutrient addition, although this analysis was intended for descriptive purposes only. In our study, we found that the genera associated with the treatments spanned all trophic groups, from primary producers to secondary consumers and decomposers. The genera most positively associated with lakes without top-predators and with nutrient addition included the predatory ciliates *Arcuospathidium* and *Paradileptus* and the diatom *Ulnaria*, whereas the predatory ciliate *Lacrymaria* was negatively associated with both treatment combinations without top-predators. In lakes with top-predators and without nutrient addition, the most associated genera included the primary consumer *Collodictyon*, the predatory ciliate *Lacrymaria* and the primary producer *Nannochloris*.

In contrast, community composition and heterogeneity were independent of nutrient addition, an unexpected result given the evidence that eutrophication has a known effect on freshwater communities across trophic levels (Carpenter et al. 1998, Smith and Schindler 2009, Ardón et al. 2021, Dunck et al. 2021). This weak response could reflect a weak bottom-up treatment that did not reach the necessary eutrophication level, as evidenced by the relatively low levels of chlorophyll *a* during the experiment (Supporting information). However, the absence of a contemporaneous signal does not necessarily indicate the absence of enrichment effects. Indeed, it has been shown that nutrients stored in lake sediments and catchment soils can sustain nutrient loading and algal blooms long after external inputs have changed (Feng et al. 2024), shaping community assembly for several years after they cease (Chase 2010).

Furthermore, added nutrients are likely to be rapidly bound in the sediments and assimilated by biota rather than accumulating in the water column (Niemistö and Lund-Hansen 2019, Hanson et al. 2023). Consistent with such a legacy effect, long-term monitoring of our lakes showed that chlorophyll *a* was consistently higher in the lakes receiving nutrients than in the other lakes from 2016 onwards, including before the 2022 experiment (Supporting information). The weak compositional response to nutrient addition is therefore unlikely to reflect a lack of bottom-up contrast between treatments. Rather, nutrient enrichment primarily increases primary production (Elser et al. 2007, Jia et al. 2024) and shifts the relative abundance of taxa (Lepère et al. 2007, Ren et al. 2017). Such changes are less visible using presence/absence data, which capture only the gain or loss of taxa, whereas abundance-based measures can reveal shifts in dominance even when the identity of the taxa present remains unchanged (Anderson et al. 2011, Hillebrand et al. 2018). Nutrient addition and top-predator absence did not interact in shaping community composition. However, nutrient addition increased chlorophyll *a* only in the absence of top-predators (Supporting information), consistent with the expectation that predators determine whether nutrient-driven production accumulates as algal biomass (Carpenter et al. 2001) and with the amplification of trophic cascades on phytoplankton under eutrophic conditions (Su et al. 2021a). The interplay between top-down and bottom-up mechanisms may thus affect the biomass of producers more than the identity of the taxa present.

Notably, our results illustrate that the facet of biodiversity measured determines whether the effects of anthropogenic stressors are detected or not. Taxonomic richness, the most commonly used metric, did not respond to the treatments, whereas community composition tended to change with top-predator absence. This difference is increasingly recognised, with richness remaining frequently stable while composition changes, because local losses of taxa are offset by gains of others (Dornelas et al. 2014, Hillebrand et al. 2018). Furthermore, the two facets of β-diversity we assessed responded differently. Top-predator absence tended to shift the composition of communities, i.e. turnover between treatments, without changing their variability within treatments, i.e. heterogeneity. These two facets describe distinct properties of communities and might not respond in the same way, e.g. communities can shift towards a different composition while remaining as similar to each other as before (Anderson et al. 2011). Hence, our results support the use of several complementary measures of biodiversity, including richness, compositional turnover and heterogeneity, to capture the full range of community responses to anthropogenic stressors (Hillebrand et al. 2018).

Taken together, our findings show that top-predator absence tended to restructure lake eukaryotic communities without changing their richness or heterogeneity, while the effects of nutrient addition were weak. These results highlight that changes in community composition can occur without detectable changes in diversity, and that assessing several components of biodiversity is necessary to capture community responses to anthropogenic stressors. The eDNA metabarcoding approach enabled such an assessment across a broad range of eukaryotic taxa within a single framework, revealing community-wide patterns that might be missed when focusing on individual taxonomic groups. Combining eDNA surveys with multi-marker approaches and quantitative methods would allow these responses to be extended to larger organisms and to changes in abundance over time. In the context of freshwater ecosystems undergoing rapid environmental change, accounting for the interplay between the loss of top-predators and nutrient enrichment is essential for developing effective conservation and management strategies.

## Acknowledgements

We thank Isabelle Domaizon and Pierre Taberlet for their comments on a first version of the manuscript, and Zoé Dumas for her advice in the lab. We also thank all members of the Centre de Recherche en Écologie Expérimentale et Prédictive & Ecotron Ile-de-France, CEREEP—Ecotron IDF. GiLo acknowledges the financial support of the Swiss National Science Foundation [grant number PZ00P3_202127].

## Use of AI tools

We used Claude (Anthropic) to assist with R code development and with editing the language of the manuscript. All code, analyses and text were checked by the authors, who take full responsibility for the content of this article.

## Authors Contributions

i. Study conception and design: JMG, LF, GeLa; (ii) Data acquisition: JMG, GeLa, MB, CS, NR, SP, SA, BD, AM, CP, SF; (iii) analysis, or interpretation of the data JMG & GiLo; (iv) First draft JMG, GiLo, LF; and (v) manuscript editing JMG, GeLa, MB, CS, NR, SP, SA, BD, AM, CP, LF & GiLo.

## Data availability

The raw DNA sequencing data generated for this study will be made publicly available upon publication on Zenodo (https://doi.org/10.5281/zenodo.18164452). Obitools scripts and metabaR R code can be downloaded from the public repository: https://github.com/JulieGuenat/Lake_biodiversity_sequencingData_processing. Codes regarding statistical analyses can be accessed from the public repository: https://github.com/JulieGuenat/Interplay_Top-Down_Bottom-up_Biodiversity.

## Conflict of interest statement

The authors declare no conflict of interest.

## Notes

### Competing Interest Statement

The authors have declared no competing interest.

