## Supplemental Data 1 for "Composition over richness: contrasting top-down and bottom-up effects on lake eukaryotic communities"

NSO
NORDIC SOCIETY OIKOS

### OIKOS

#### Supplemental Information for:

### Composition over richness: contrasting top-down and bottom-up effects on lake eukaryotic communities

Table S2. Fate of reads and unique sequences across the OBITools bioinformatic processing steps. ... 28

Table S3. MetabaR checks and threshold values. ... 29

Table S4. Effect of metabaR quality filtering on reads and MOTU richness by sequencing plate and marker. ... 30

Table S5: Inertia partition of the canonical correspondence analysis (CCA) of eukaryotic genus composition. ... 31

Table S6. Eigenvalues of the canonical correspondence analysis (CCA) of eukaryotic genus composition. ... 32

Table S7: Permutational analysis of variance (PERMANOVA) on the canonical correspondence analysis (CCA) of eukaryotic genus composition. ... 33

Table S8. Scores and trophic groups of the 19 eukaryotic genera most strongly associated with each treatment combination. ... 34

Table S9. Fixed effects of the generalized linear mixed model (GLMM) of within-treatment community heterogeneity. ... 35

Table S10. Type II Wald $\chi^2$ tests for the fixed effects of the generalized linear mixed model (GLMM) of within-treatment community heterogeneity. ... 36

Table S11. Fixed-effect estimates from the generalised linear mixed models (GLMMs) of taxonomic richness ($\alpha$-diversity) at six taxonomic levels ($n = 144$ samples from 12 lakes over the 12 fully sampled months). ... 37

Table S12. Type II Wald $\chi^2$ tests of the fixed effects in the generalized linear mixed models (GLMMs) of taxonomic richness ($\alpha$-diversity) at six taxonomic levels ($n = 144$ samples from 12 lakes over 12 month) ... 39

### Supplementary Material and Methods 1: Description of the Artificial Lakes Platform CEREEP

The Artificial Lake consists of 16 artificial lakes of 15 x 30 m (Fig. SMM1.1), with a total volume of 700 $m^3$ of water. These lakes were created between 2013 and 2014 and aim to replicate the structure of natural lakes. Thus, the lakes were dug to obtain a littoral zone composed of 20 cm of arable soil and a dense community of macrophytes, followed by a pelagic zone with a slope of 45° which reaches the bottom of the lake at a depth of 3 m composed of 30 cm of sand from the Loire River.

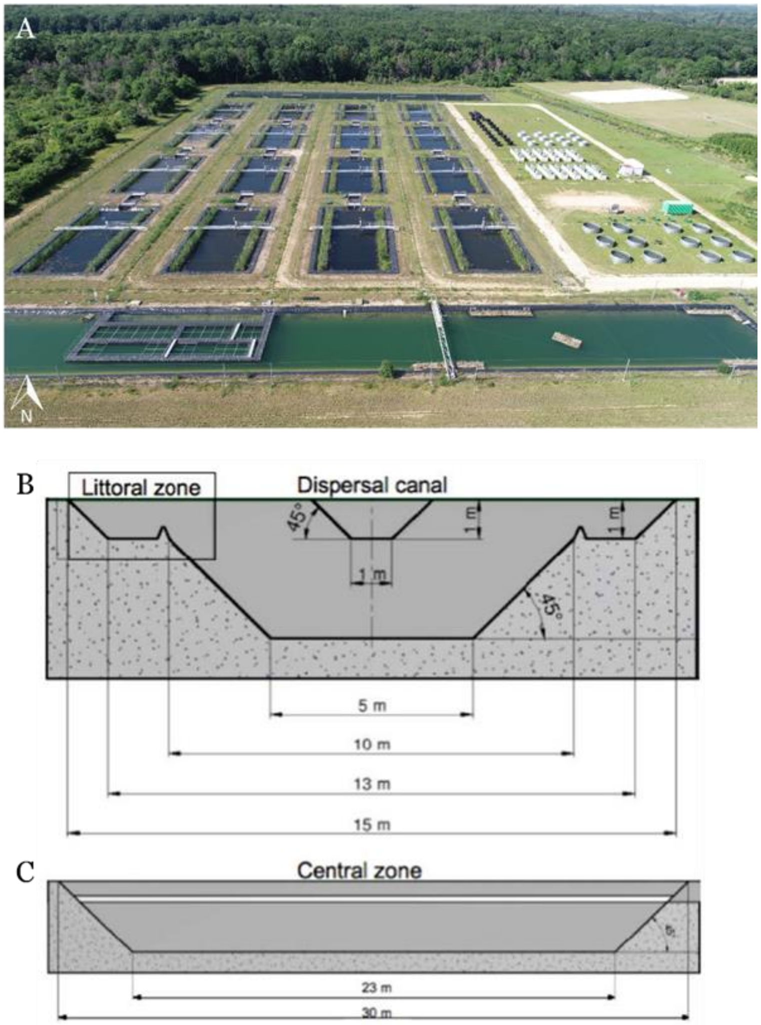

Fig. SMM1.1: Artificial Lake Platform of Planaqua on the CNRS-ENS field station in Nemours (France). **A.** Aerial view of the platform, **B.** cross section of the lake showing the different zone and dimension, and **C.** Longitudinal section of the Lake.

In January 2022, the lakes were emptied to obtain a contrasted treatment prior to the experiment. Following the emptying of the lakes, they were filled with water that was previously homogenized in the reservoir lake (Fig. SMM1.1 A). In each of the 16 lakes, 100 roaches (*Rutilus rutilus*) were introduced. In addition, in half of the lakes, 41 or 42 perches (*Perca fluvivalis*) were added. On the $23^{rd}$ of June and on the $1^{st}$ of August 2022, 147 g of phosphorus and 957.2 g of Nitrogen were added in half of the lakes. Although nutrient additions in this experiment were initiated in mid-June and August 2022, it is important to note that the same lakes have been subject to nutrient treatments since their creation. Consequently, even though our sampling began in April 2022, prior to the experimental nutrient additions, the sediments and organic matter within these lakes already contained residual nutrients from earlier treatments. This phenomenon is referred to as a legacy effect, which describes the persistent influence of past nutrient inputs on current ecological conditions. Legacy effects can alter baseline nutrient levels, affect biogeochemical cycling, and influence biological responses in ways that may confound or interact with experimental treatments. Therefore, when interpreting the results of this study, it is essential to consider that the nutrient dynamics observed are not solely the result of the 2022 additions but also reflect the cumulative impact of historical nutrient enrichment embedded in the lake systems.

### Supplementary Material and Methods 2: Treatment validation

#### *SMM2.1: Predator manipulation*

Since our conclusions are based on the hypothesis that the top-predator treatment (presence of perch) established effective top-down control, we validated the manipulation directly. Successful predator manipulation should reduce the abundance of the intermediate consumer (roach) in lakes where top-predators are present compared to lakes without top-predators. We therefore surveyed fish communities in November 2022 (mid-experiment) and tested this hypothesis using three complementary data sources: **(i)** roach abundance, **(ii)** roach size structure, and **(iii)** mark–recapture structure. Consistent effects across these independent measures would confirm that perch functioned as effective top-predators on roach.

***Methods.*** All lakes were stocked with 100 roach at introduction (January–February 2022); the six Pred+ lakes additionally received 41–42 perch each. Fish communities were surveyed by trawl netting over seven days in November 2022, 10 months after introduction. Captured fish were identified and measured (total length, mm); roach were individually marked to enable mark–recapture across passes, and perch presence was recorded per lake. All raw data are presented in Table SMM2.1.1.

We assessed the top-predator manipulation with three complementary lines of evidence. **(i)** Roach abundance (total captures per lake) was modelled with a negative-binomial GLM (nbinom2, log link): n_roach ~ Predator × Nutrient. **(ii)** Roach size structure (juvenile vs adult counts per lake, juveniles <100 mm) was modelled with a beta-binomial GLM (logit link): cbind(n_juvenile, n_adult) ~ Predator. **(iii)** Recapture structure (recaptures vs new captures per lake), an inverse index of surviving population size, was modelled with a beta-binomial GLM (logit link): cbind(Recapture, Capture + Mark) ~ Predator. Both beta-binomial models (size structure (ii) and recapture (iii)) used this reduced structure: at the per-lake sample sizes available ($n = 12$), the full crossed model was unstable (interaction poorly identified, residual quantile deviations detected). Where the crossed structure was estimable (roach abundance (i)), the Predator × Nutrient interaction was non-significant ($\chi^2 = 2.0$, $p = 0.16$), indicating predator effects did not depend on nutrient treatment. Models were fitted in glmmTMB (version 1.1.9, Brooks et al., 2017), model adequacy was assessed with DHARMa simulated residuals (version 0.4.6, Hartig, 2022), and terms were tested with type II Wald $\chi^2$ tests (car).

**Results.** The predator manipulation produced the intended top-down contrast across all three lines of evidence (Table SMM2.1.2, Table SMM2.1.3, Fig SMM2.1.1). **(i)** Roach were less abundant in presence of top-predator lakes than in absence of top-predator (negative-binomial

GLM, Wald $\chi^2_1 = 46.4$, $p < 0.001$), and this reduction was independent of nutrient treatment (no Predator × Nutrient interaction, $\chi^2_1 = 2.0$, $p = 0.16$; no main effect of nutrients, $\chi^2_1 = 0.20$, $p = 0.65$). The same pattern is apparent relative to the common stocking baseline of 100 roach per lake, with abundance increasing in absence of top-predator but collapsing in presence of top-predator (Fig SMM2.1.1b). **(ii)** In presence of top-predator, there were larger roach adults, and a lower proportion of juveniles than in absence of top-predator (beta-binomial GLM, Wald $\chi^2_1 = 5.7$, $p = 0.017$), consistent with size-selective predation on small roach. **(iii)** Recaptures were greater during November fishing in presence of top-predator than in absence of top-predator (beta-binomial GLM, Wald $\chi^2_1 = 16.5$, $p < 0.001$), as expected when a strongly depleted population yields repeated recaptures of the few survivors, corroborating the abundance reduction in (i) through sampling saturation. Perch were confirmed present in all six predator lakes (1–4 individuals captured per lake; Table SMM2.1.1)

**Perch catchability.** Few perch were captured during the November survey (1–4 individuals per lake; Table SMM2.1.1), despite ~41–42 having been introduced to each predator lake. This reflects the low catchability of perch with the trawl gear used. Perch are visually oriented, structure-associated and effective at avoiding nets, whereas the survey was optimised for shoaling roach in open water. The November perch captures should therefore be interpreted as presence confirmation only, not as an abundance estimate; low catch does not indicate low perch survival: the strong, size-selective reduction of roach (i–iii) is itself functional evidence that perch persisted and foraged effectively throughout the experiment.

**Conclusion.** Three independent lines of evidence converge on the same result: roach were less abundant, shifted toward large adults, and showed near-complete recapture in presence of top-predator, while perch were confirmed present in all six lakes. Together these results demonstrate that the top-predator manipulation established effective, size-selective top-down control on the intermediate consumer, validating its use as a top-predator treatment in the main analyses.

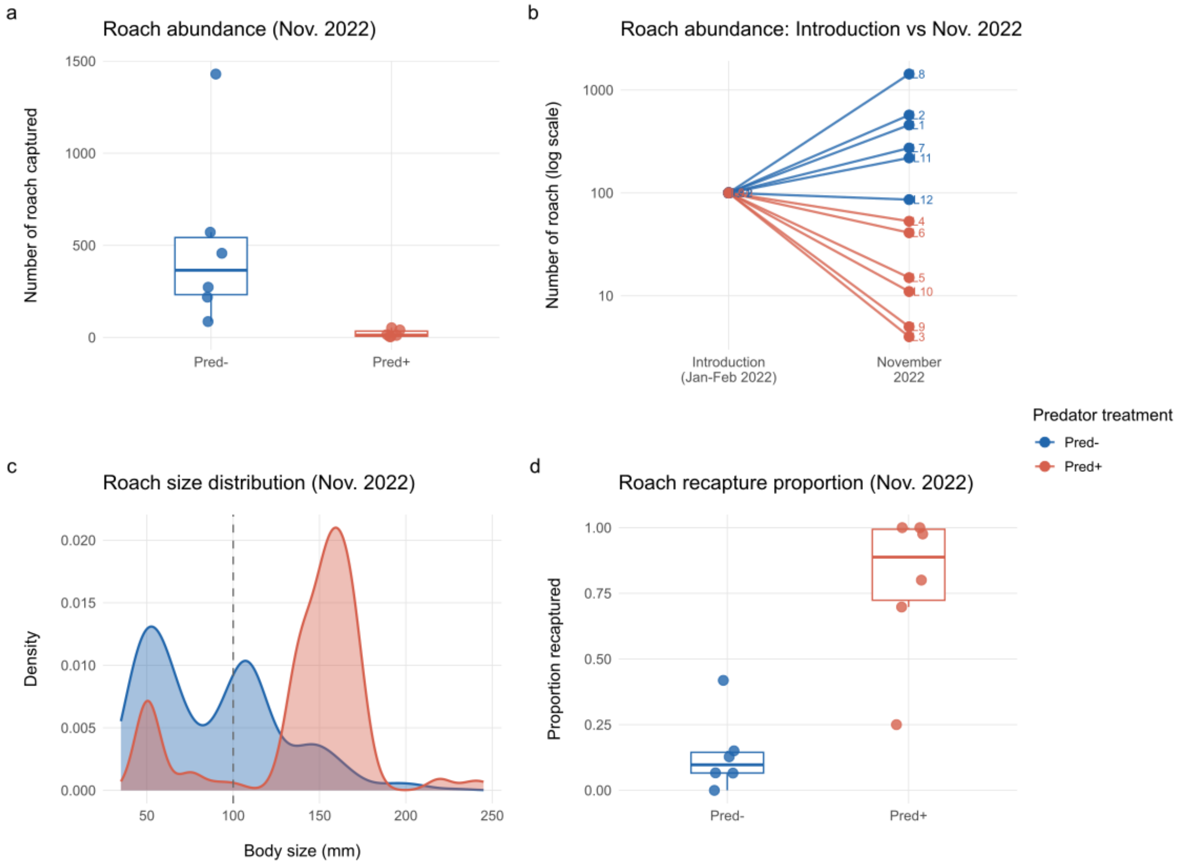

*Fig. SMM2.1.1: Validation of the top-predator manipulation, shown as four independent lines of evidence (November 2022 fish survey; n = 6 lakes without top-predator "Pred−" and 6 lakes with top-predator "Pred+" lakes). **(a)** Roach abundance (total captures per lake); boxplots show median and interquartile range, points are individual lakes. **(b)** Roach abundance per lake at introduction (Jan–Feb 2022) versus November 2022 (log scale); lines connect the same lake, labelled by lake ID. **(c)** Roach body-size distribution (kernel density of individual total lengths); the dashed line marks the 100 mm juvenile threshold. **(d)** Proportion of November captures that were recaptures per lake. In all panels, blue = Pred−, red = Pred+. Points are observed (raw) values.*

*Table SMM2.1. 1: Per-lake raw data from the November 2022 fish survey underlying the predator-manipulation validation. For each lake, treatment (Pred±/Nutr±), the number of roach and perch introduced (January–February 2022) and captured (November 2022), and roach population metrics: proportion of juveniles (<100 mm), mean body size (total length, mm) and proportion of captures that were recaptures. Roach were stocked at 100 per lake in all treatments; perch (~41–42 per lake) were added only to predator lakes. Proportion-juvenile, mean-size and proportion-recaptured refer to roach; perch values are capture counts only (see Perch catchability).*

| | | Roach | | | | | Perch | |
|---|---|---|---|---|---|---|---|---|
| Lake | Treatment | Introduced | Nov 2022 | Prop. Juv. | Mean size (mm) | Prop. recaptured | Introduced | Nov 2022 |
| L1 | Pred-/Nutr+ | 100 | 457 | 0.6 | 86 | 0.07 | 0 | 0 |
| L11 | Pred-/Nutr+ | 100 | 219 | 0.42 | 112 | 0.13 | 0 | 0 |
| L8 | Pred-/Nutr+ | 100 | 1430 | 1 | 47 | 0 | 0 | 0 |
| L3 | Pred+/Nutr+ | 100 | 4 | 0.5 | 105 | 0.25 | 42 | 3 |
| L6 | Pred+/Nutr+ | 100 | 41 | 0 | 157 | 0.98 | 42 | 4 |
| L9 | Pred+/Nutr+ | 100 | 5 | 0 | 154 | 1 | 41 | 1 |
| L10 | Pred+/Nutr- | 100 | 11 | 0 | 151 | 1 | 41 | 3 |
| L4 | Pred+/Nutr- | 100 | 53 | 0.3 | 129 | 0.7 | 42 | 3 |
| L5 | Pred+/Nutr- | 100 | 15 | 0.2 | 136 | 0.8 | 42 | 3 |
| L12 | Pred-/Nutr- | 100 | 86 | 0.08 | 127 | 0.42 | 0 | 0 |
| L2 | Pred-/Nutr- | 100 | 571 | 0.49 | 96 | 0.07 | 0 | 0 |
| L7 | Pred-/Nutr- | 100 | 273 | 0.64 | 88 | 0.15 | 0 | 0 |

*Table SMM2.1. 2: Coefficient estimates from the three generalized linear models validating the predator manipulation: roach abundance (negative-binomial GLM), roach size structure (beta-binomial GLM, reduced ~ Predator model), and recapture proportion (beta-binomial GLM). For each model term, the estimate (on the link scale), standard error, z-value and p-value are given. Predator and Nutrient are coded 0/1 (absent/present).*

| Model | Term | Estimate | SE | z | p | Sig. |
|---|---|---|---|---|---|---|
| (i) Roach abundance (NB) | (Intercept) | 5.737 | 0.447 | 12.84 | **9.37E-38** | *** |
| | Predator | -2.466 | 0.641 | -3.85 | **0.000119** | *** |
| | Nutrient | 0.817 | 0.631 | 1.29 | 0.195 | |
| | Predator:Nutrient | -1.275 | 0.91 | -1.4 | 0.161 | |
| (ii) Size structure (beta-binomial) | (Intercept) | 0.416 | 0.509 | 0.82 | 0.414 | |
| | Predator | -1.99 | 0.837 | -2.38 | **0.0174** | * |
| (iii) Recapture (beta-binomial) | (Intercept) | -1.888 | 0.539 | -3.5 | 0.000457 | *** |
| | Predator | 3.357 | 0.826 | 4.06 | **4.87E-05** | *** |

*Table SMM2.1. 3: Type II Wald $\chi^2$ tests for the three models in Table SMM2.1.2. For each term, the $\chi^2$ statistic, degrees of freedom and p-value are given. The size-structure model includes only the Predator term (see Methods).*

| Model | Term | Chisq | Df | p | Sig. |
|---|---|---|---|---|---|
| (i) Roach abundance (NB) | Predator | 46.37 | 1 | **9.78E-12** | *** |
| | Nutrient | 0.2 | 1 | 0.654 | |
| | Predator:Nutrient | 1.96 | 1 | 0.161 | |
| (ii) Size structure (beta-binomial) | Predator | 5.66 | 1 | **0.0174** | * |
| (iii) Recapture (beta-binomial) | Predator | 16.5 | 1 | **4.87E-05** | *** |

##### *SMM2.2: Nutrients manipulation*

The nutrient manipulation differs fundamentally from the predator manipulation: nutrients have been added to the same lakes annually since 2014, making it a decade-long press rather than a single pulse. We therefore validated it in two complementary ways: (i) whether the manipulation left a contemporaneous signal in the 2022 experimental water column (dissolved nutrients and algal biomass), and (ii) whether a legacy of enrichment was already detectable in these lakes before the experiment began. Because a long history of loading into the same basins is expected to accumulate in the sediment and be rapidly assimilated by biota, we anticipated that the manipulation would be more clearly expressed as a persistent legacy signal than as elevated instantaneous water-column concentrations.

**Methods.** *Contemporaneous water column (2022–2023)*. Algal biomass was measured monthly as chlorophyll *a* with a BBE fluoroprobe (µg/L); dissolved nutrients ($PO_4^{3-}$, and dissolved inorganic nitrogen, DIN = $NO_3^-$ + $NO_2^-$ + $NH_4^+$) were measured in April, June and September 2022 and January 2023 ($PO_4$ additionally, DIN also in March 2023). Each was modelled with a generalized linear mixed model (Gamma, log link) with the crossed experimental structure and a lake random intercept: response ~ Nutrient × Predator + (1 | Lake_ID).

*Legacy baseline (2016–2023)*. We used the pre-experimental and contemporaneous fluoroprobe record (monthly chlorophyll *a*, 2016–2023; 984 measurements across the 12 lakes) to test whether nutrient-treatment lakes were already enriched before the 2022 experiment. Because the introduced predators (pike) did not establish before 2022, no predator contrast existed prior the experimental period; we therefore modelled chlorophyll *a* against the nutrient contrast alone, with random intercepts for lake, year and month to account for repeated measures and seasonal variation: log(chla) ~ Nutrient + (1 | Lake_ID) + (1 | year) + (1 | month). Model adequacy was assessed with DHARMa simulated residuals; terms were tested with type II Wald $\chi^2$ (car). Models were fitted in glmmTMB (v.1.1.9).

**Results.** *Contemporaneous water column.* During the experiment, neither dissolved nutrients nor algal biomass showed a clear nutrient-treatment signal. Water-column $PO_4$ and DIN did not differ with nutrient treatment ($PO_4$: $\chi^2_1 = 0.60$, $p = 0.44$; DIN: $\chi^2_1 = 0.21$, $p = 0.64$), predator treatment, or their interaction (all $p > 0.5$; Table SMM2.2.2, Fig. SMM2.2.1). Notably, the single largest DIN value (L4, September; 975 µg/L, of which 962 µg/L was $NH_4^+$) occurred in a lake that received **no** nutrient additions, underscoring the decoupling between the nutrient treatment and instantaneous water-column concentrations; excluding this point did not change the result.

BBE chlorophyll *a* likewise showed no nutrient or predator main effect (both $p > 0.10$), though a weak Nutrient × Predator interaction was detected ($\chi^2_1 = 5.02$, $p = 0.025$), reflecting a positive nutrient effect on algal biomass only in the absence of predators (Fig. SMM2.2.2). We interpret the contemporaneous water-column results cautiously (see below) and do not treat them as the primary validation.

*Legacy baseline.* Across the six pre-experimental years and the two experimental years (2016–2023), chlorophyll *a* was substantially higher in nutrient-treatment lakes than in the others (log-Gaussian LMM, Wald $\chi^2 = 15.375$, $p < 0.0001$, coef. = 0.297 i.e. +34.5% model-adjusted; Table SMM2.2.3, Fig SMM2.2.3). This difference was consistent across years (Fig. SMM2.2.2). The nutrient-treatment lakes were therefore already measurably and persistently enriched before the 2022 experiment began.

**Interpretation.** The two lines of evidence are complementary rather than contradictory. A decade of nutrient loading into the same lakes produced a clear, persistent legacy of elevated algal biomass (baseline result), yet this enrichment was not expressed as elevated instantaneous dissolved nutrients during the experiment. This is expected for a legacy-dominated system: added nutrients are rapidly bound in sediment and assimilated by algae and biofilm rather than accumulating as a standing water-column stock, so a snapshot water sample is a poor indicator of long-term loading. The sediment retained through the 2022 drainage (performed to recover fish, not to reset the system) physically carried this legacy pool into the experiment. The ammonium-dominated DIN pulse in a no-nutrient lake is consistent with internal (sediment) nitrogen release rather than experimental loading. We validate the nutrient manipulation on the strength of the multi-year legacy signal in algal biomass.

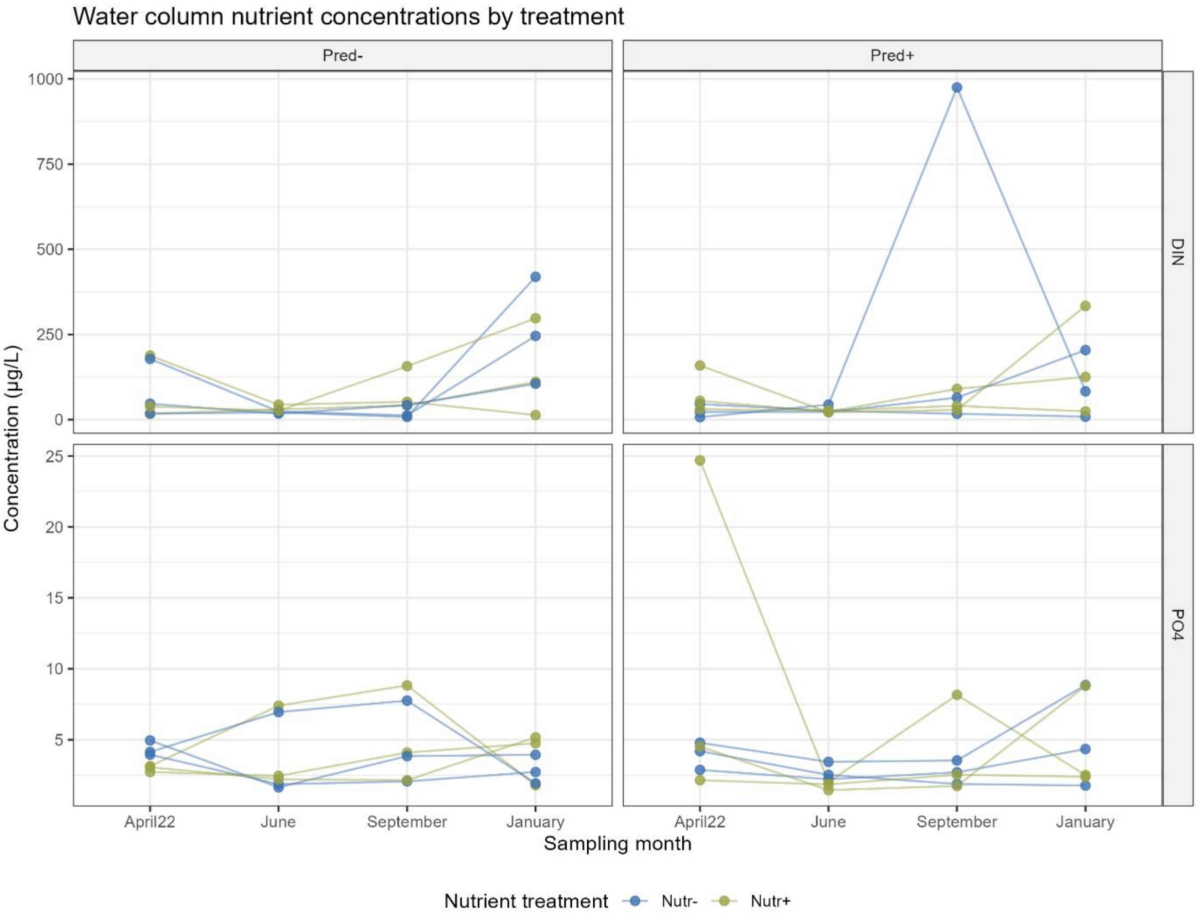

*Figure SMM2.2. 1: Water-column nutrient concentrations (µg/L) measured at four time points during the experiment (April 2022, June 2022, September 2022, January 2023), by nutrient treatment (Nutr+: nutrient-enriched, olive; Nutr−: unenriched, blue) and predator treatment (Pred−: predator-absent; Pred+: predator-present). Top row: dissolved inorganic nitrogen (DIN = $NO_3^-$ + $NO_2^-$ + $NH_4^+$); bottom row: phosphate ($PO_4^{3-}$). Each line represents one lake. Note the spike in DIN in one Nutr− lake (Pred+, September 2022; L4, 975 µg/L predominantly as $NH_4^+$) is consistent with internal sediment nitrogen release rather than experimental loading.*

**Limitation.** We did not measure sediment nutrient pools directly, so the sediment-mediated mechanism is inferred from the water-column and chlorophyll evidence rather than demonstrated. The persistent baseline chlorophyll enrichment nonetheless provides a direct, integrative measure of the accumulated effect of long-term nutrient loading.

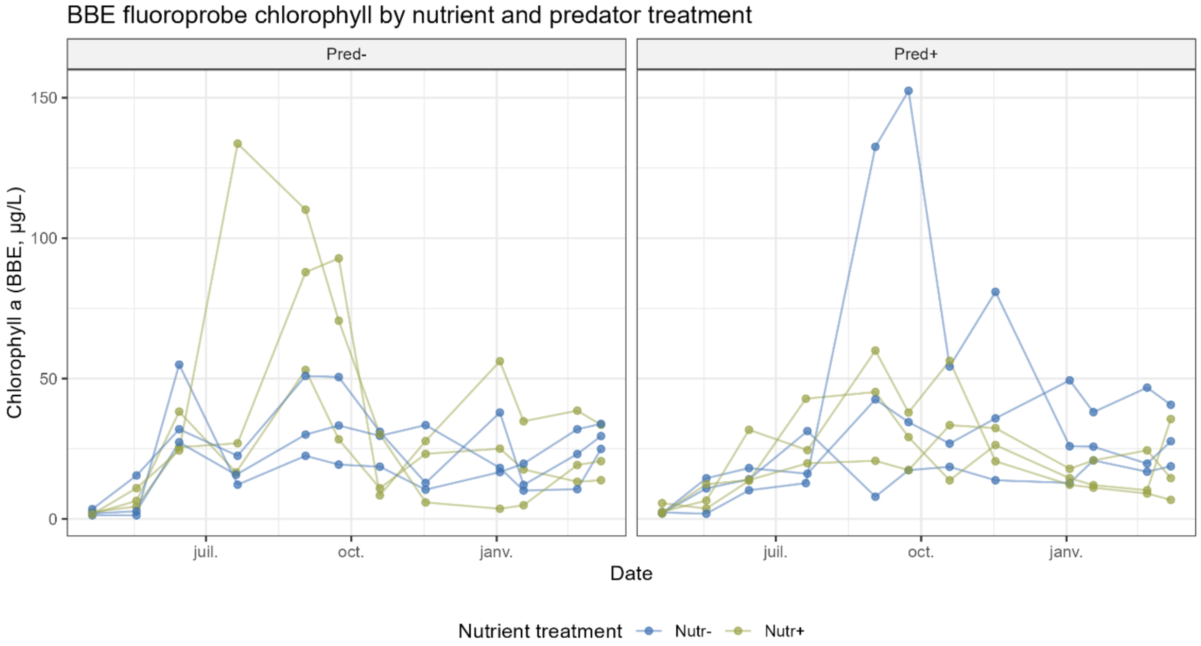

*Figure SMM2.2.2: Chlorophyll a concentration (BBE fluoroprobe, µg/L) measured monthly in each lake during the experiment (April 2022–April 2023), by nutrient treatment (Nutr+: nutrient-added, olive; Nutr−: no nutrient added, blue) and predator treatment (Pred−: top-predator absence; Pred+: top-predator presence). Each line represents one lake.*

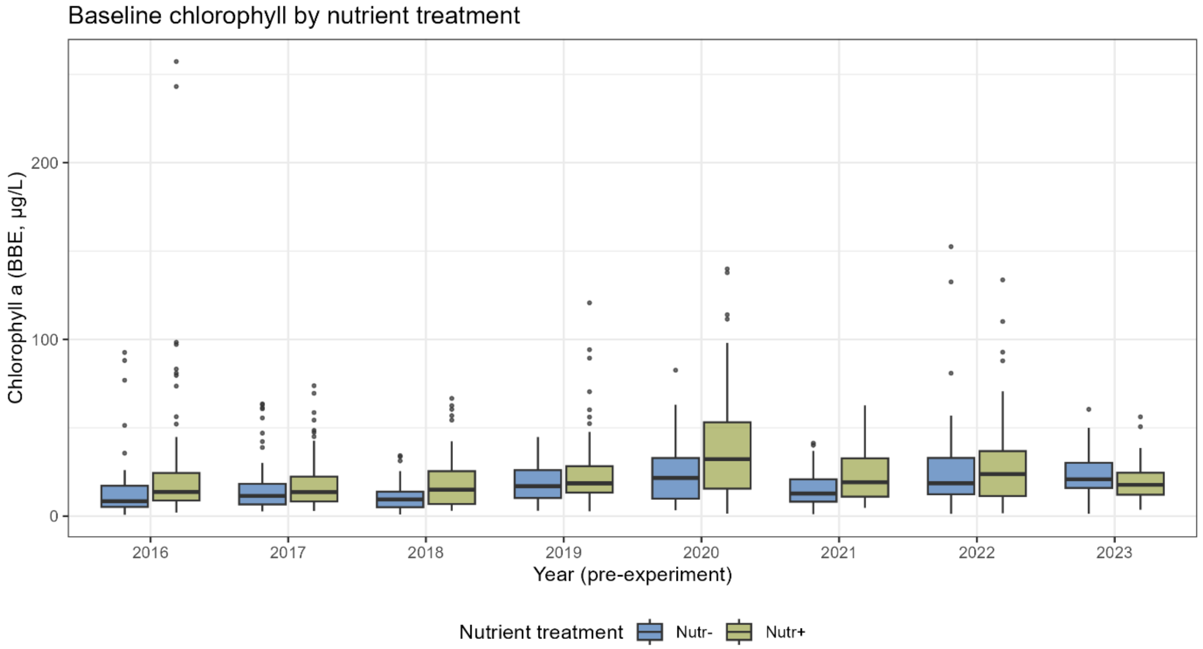

*Figure SMM2.2. 3: Chlorophyll a concentration (BBE fluoroprobe, µg/L) by year and nutrient treatment (Nutr+: nutrient-enriched, olive; Nutr−: unenriched, blue) across the full monitoring period (2016–June 2023; n = 984 measurements, 12 lakes).*

*Table SMM2.2.1: Coefficient estimates from the generalized linear mixed models. Three models describe the contemporaneous (2022–2023) water column (BBE fluoroprobe chlorophyll a, $PO_4$, and dissolved inorganic nitrogen (DIN = $NO_3^-$ + $NO_2^-$ + $NH_4^+$); each fitted as ~ Nutrient × Predator + (1 | Lake_ID) with a Gamma (log-link) family). The fourth describes the pre-experimental legacy and experimental baseline (2016–2023), fitted as log(chla) ~ Nutrient + (1 | Lake_ID) + (1 | year) + (1 | month) with a Gaussian family; because the predator treatment was not effective before 2022, only the nutrient is estimated. For each term, the estimate (on the model's link scale), standard error, z-value and p-value are given; Nutrient is coded 0/1 (absent/present). Marginal $R^2$ (variance explained by the fixed effects) and conditional $R^2$ (variance explained by fixed and random effects together) are reported once per model. Significance codes: *** $p < 0.001$, ** $p < 0.01$, * $p < 0.05$.*

| Model | Term | Estimate | SE | z | p | Sig | Marginal $R^2$ | Conditional R |
|---|---|---|---|---|---|---|---|---|
| Chlorophyll a (BBE, 2022) | (Intercept) | 3.105 | 0.146 | 21.26 | **2.79e-100** | *** | 0.053 | 0.064 |
| | Nutrient | 0.333 | 0.207 | 1.61 | 0.108 | | | |
| | Predator | 0.299 | 0.217 | 1.38 | 0.167 | | | |
| | Nutrient:Predator | -0.683 | 0.305 | -2.24 | **0.0251** | * | | |
| PO4 (2022) | (Intercept) | 1.329 | 0.218 | 6.11 | **1.01e-09** | *** | 0.034 | 0.218 |
| | Nutrient | 0.051 | 0.308 | 0.17 | 0.868 | | | |
| | Predator | -0.065 | 0.308 | -0.21 | 0.833 | | | |
| | Nutrient:Predator | 0.24 | 0.438 | 0.55 | 0.584 | | | |
| DIN (2022) | (Intercept) | 4.436 | 0.359 | 12.34 | **5.38e-35** | *** | 0.012 | 0.184 |

| | | | | | | | | |
|---|---|---|---|---|---|---|---|---|
| | Nutrient | -0.103 | 0.508 | -0.2 | 0.84 | | | |
| | Predator | -0.023 | 0.53 | -0.04 | 0.965 | | | |
| | Nutrient:Predator | -0.137 | 0.729 | -0.19 | 0.851 | | | |
| Baseline chla (2016-2022) | (Intercept) | 2.618 | 0.165 | 15.91 | **5.03e-57** | *** | 0.026 | 0.338 |
| | Nutrient | 0.297 | 0.076 | 3.92 | **8.81e-05** | *** | | |

*Table SMM2.2.2: Type II Wald $\chi^2$ tests for the four models in Table SMM2.2.2. For each term, the $\chi^2$ statistic, degrees of freedom and p-value are given. The baseline model (2016–2021) includes only the nutrient term, as no predator contrast existed before 2022 (see Methods). Significance codes: *** $p < 0.001$, ** $p < 0.01$, * $p < 0.05$.*

| Model | Term | Chisq | Df | p | sig |
|---|---|---|---|---|---|
| Chlorophyll a (BBE) | Nutrient | 0 | 1 | 0.953 | |
| | Predator | 0.15 | 1 | 0.703 | |
| | Nutrient:Predator | 5.02 | 1 | 0.0251 | |
| PO4 | Nutrient | 0.6 | 1 | 0.439 | |
| | Predator | 0.06 | 1 | 0.808 | |
| | Nutrient:Predator | 0.3 | 1 | 0.584 | |
| DIN | Nutrient | 0.21 | 1 | 0.644 | |
| | Predator | 0.06 | 1 | 0.801 | |
| | Nutrient:Predator | 0.04 | 1 | 0.851 | |
| Baseline chla (2016-2022) | Nutrient | 15.38 | 1 | **8.81e-05** | *** |

#### Figure S1. Sampling equipment

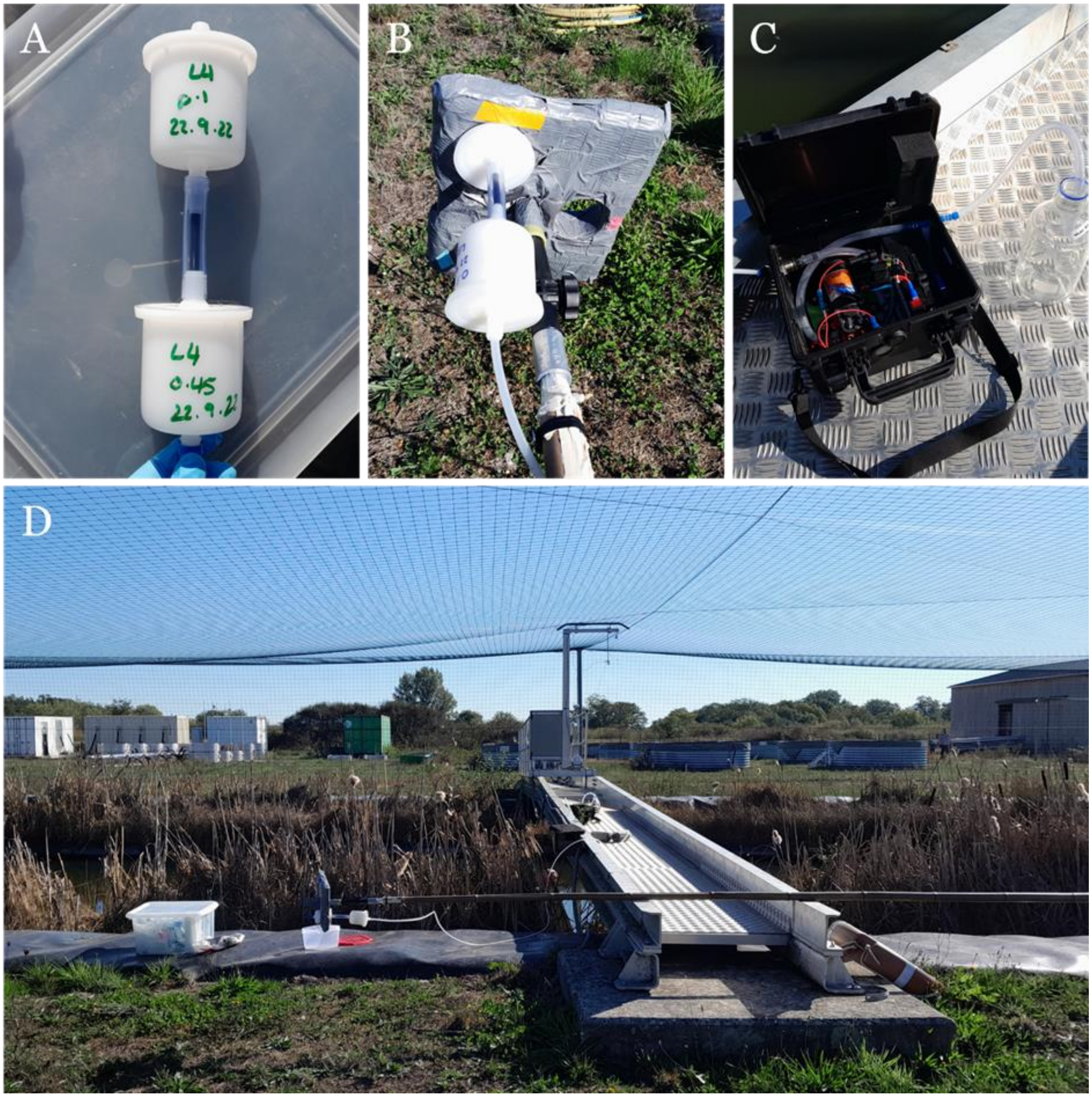

**A.** Connection between 0.45 and 0.1 µm filter pore (Waterra. Calgary. Alberta. Canada) by mean of a 7.5 cm and 4.6 mm plastic tube. To prevent water from seeping into the 0.1 µm without first passing through the 0.45 µm filter. an additional tube approximately 7.5 cm long 10 mm in diameter is added to connect the capsules; **B.** The pair of capsules is then put on a home-made holder; **C.** Waterra filtration system. consisting of a membrane pump connected to a battery; **D.** Global view of the sampling device.

#### Figure S2. Relative Read Abundance per Primer Pair

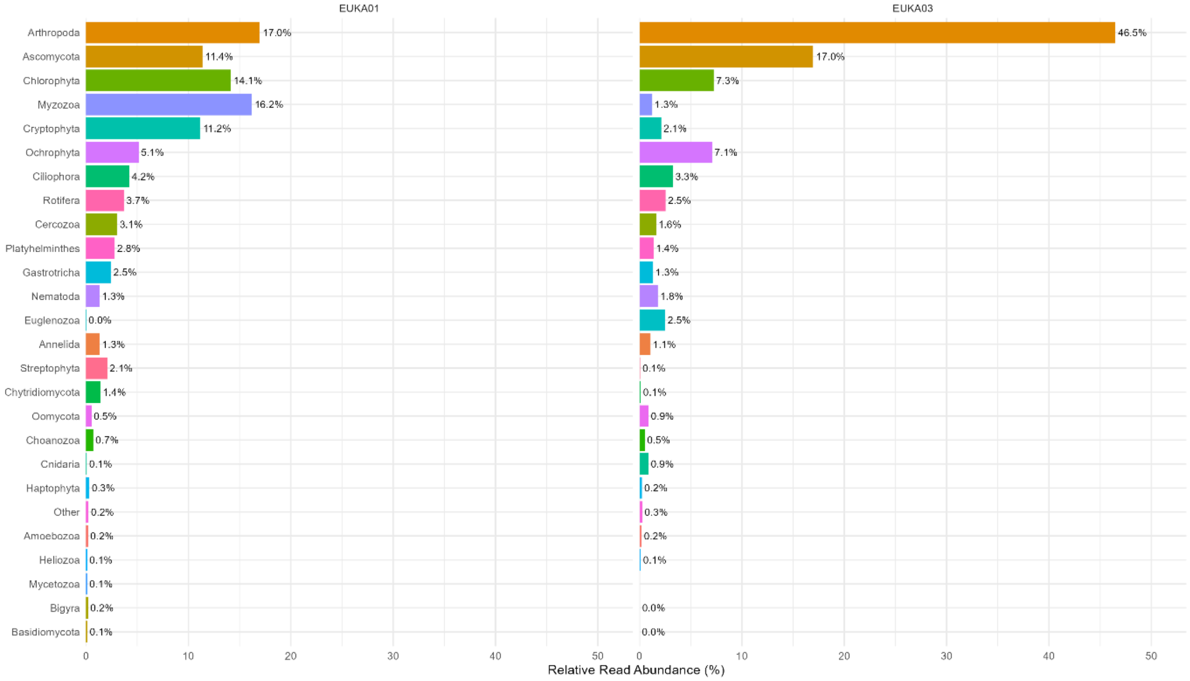

Relative read abundance (RRA) of eukaryotic phyla detected by eDNA metabarcoding using the EUKA01 and EUKA03 markers across monthly water samples ($n = 165$ and $n = 175$ samples respectively). Only phyla with RRA $\geq 0.1\%$ in at least one marker are shown; remaining phyla are grouped as "Other". RRA was calculated as the proportion of reads assigned to each phylum relative to the total number of reads per marker.

### Figure S3. Number of MOTUs detected per Phyla per marker

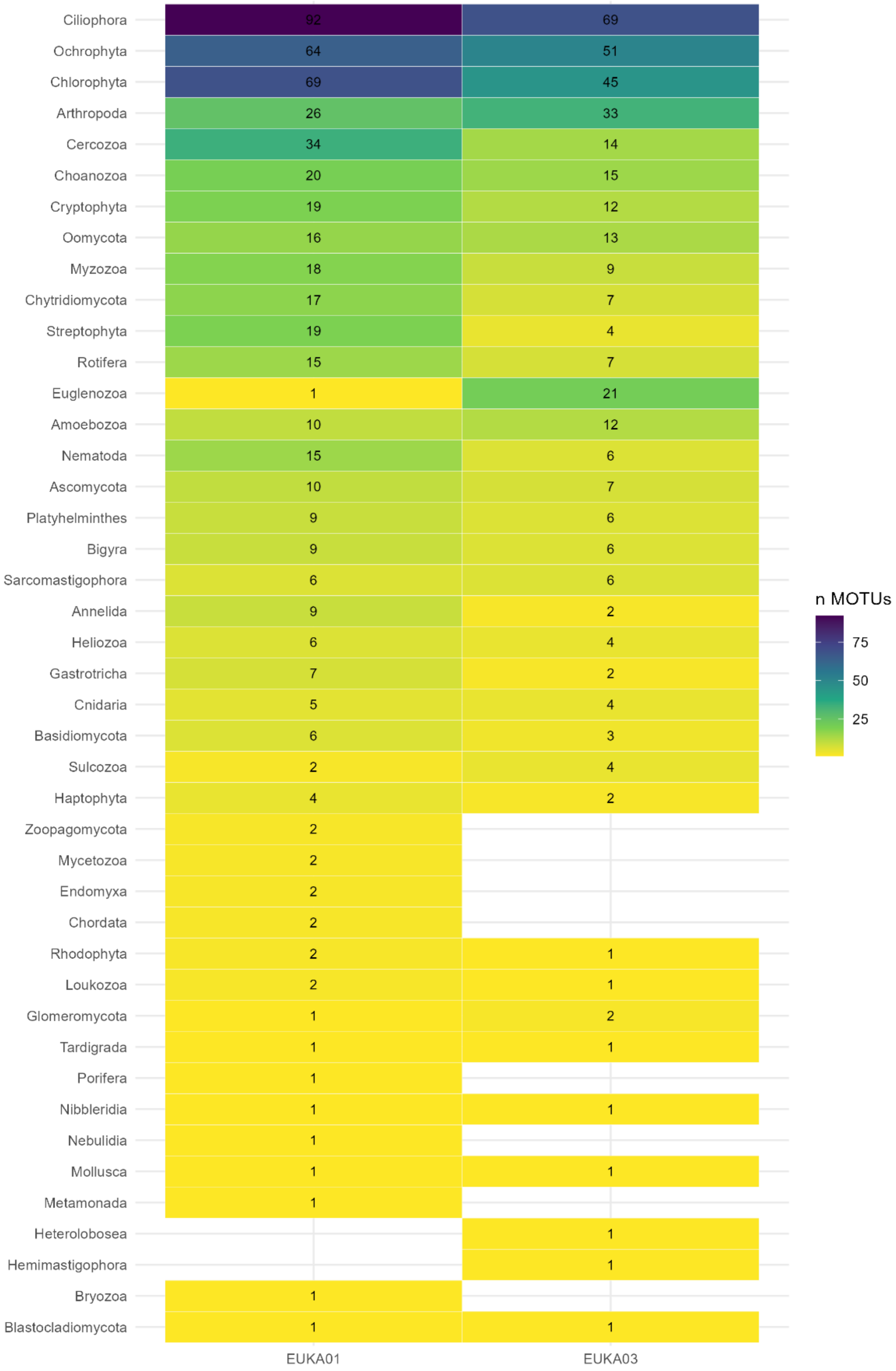

Number of MOTUs detected per eukaryotic phylum for each marker (EUKA01 and EUKA03). Values represent the total number of unique MOTUs assigned to each phylum after quality filtering, taxonomic verification against GBIF and WoRMS databases, and restriction to aquatic taxa.

### Figure S4. Taxonomic complementarity between Euka01 and Euka03 markers

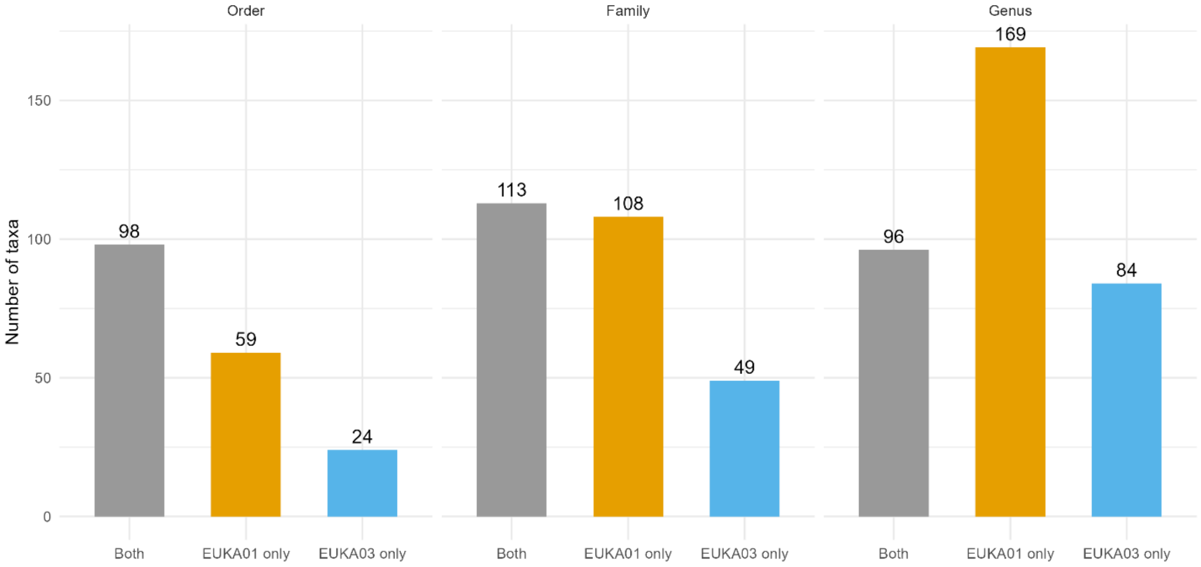

Taxonomic complementarity between the EUKA01 and EUKA03 markers at the order, family, and genus level. Bars indicate the number of taxa detected exclusively by EUKA01 (orange), exclusively by EUKA03 (blue), or by both markers (grey). Note that because EUKA01 and EUKA03 amplify different regions of the 18S rRNA gene, complementarity was assessed at the taxonomic level rather than at the MOTU level.

#### Figure S5. Rarefaction curves for both markers

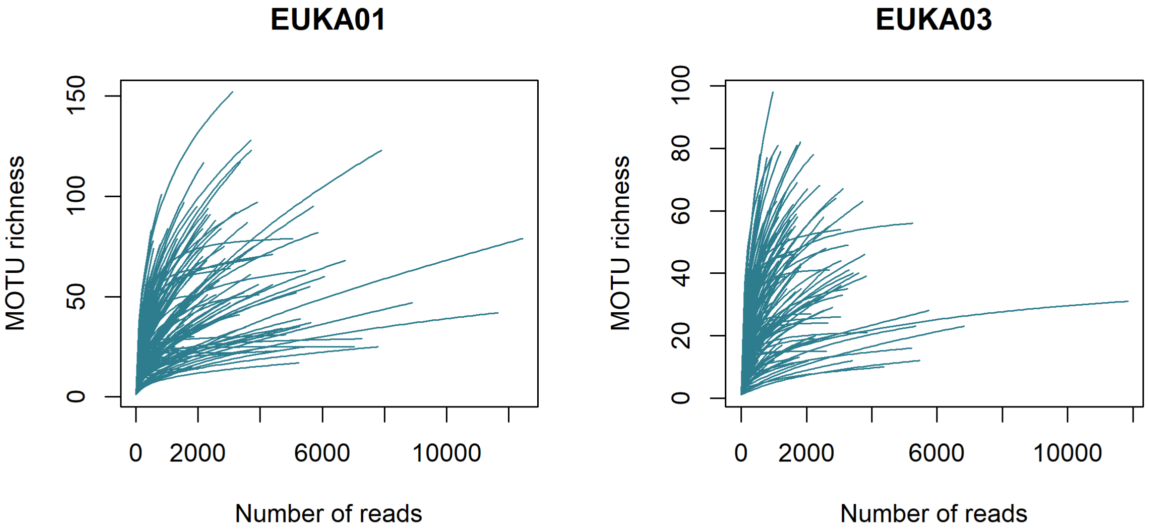

Rarefaction curves for each water sample, separately for EUKA01 (n = 165 samples) and EUKA03 (n = 174 samples). Each curve shows the cumulative number of MOTUs detected as a function of sequencing depth (number of reads). Curves were generated using the rarecurve function in the vegan R package, with read counts rounded to integers prior to analysis.

#### Figure S6. Relationship between MOTU richness and mean read depth for each marker

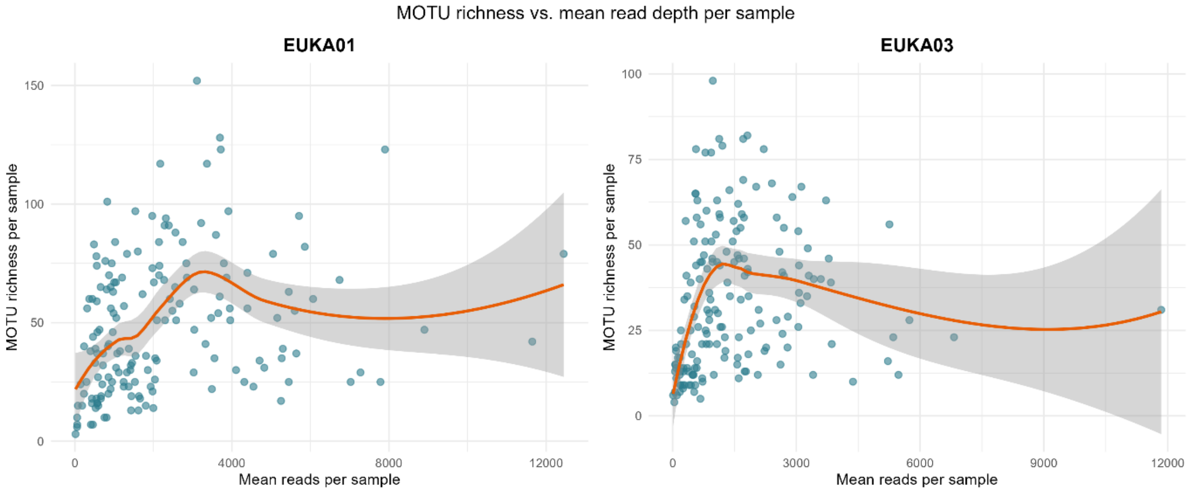

Relationship between MOTU richness and mean read depth per sample for EUKA01 and EUKA03 markers. Each point represents one water sample. The orange line shows a LOESS smoother with 95% confidence interval. MOTU richness was calculated as the number of MOTUs with at least one read in a given sample after quality filtering and restriction to aquatic taxa. Spearman correlation between read depth and MOTU richness: EUKA01: $\rho = 0.372$, $p < 0.001$; EUKA03: $\rho = 0.391$, $p < 0.001$.

#### Figure S7. Relationship between mean read depth per sample and volume of water filtered

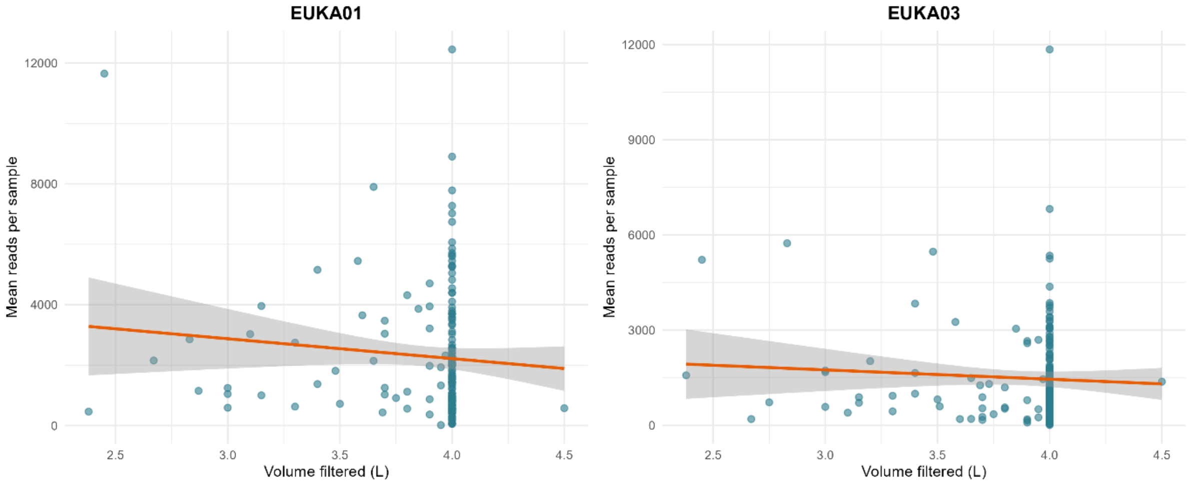

Relationship between mean read depth per sample and volume of water filtered, for EUKA01 and EUKA03 markers. Each point represents one water sample. The orange line shows a linear regression with 95% confidence interval. The volume of water filtered ranged from 2.38 to 4.5 L (median = 4 L), with no significant correlation with read depth (Spearman's $rho = -0.09$, $p = 0.23$ for EUKA01; $rho = 0.05$, $p = 0.50$ for EUKA03), indicating that variation in filtered volume did not systematically bias sequencing depth.

### Figure S8. Composition of the phylum Arthropoda detected by eDNA metabarcoding

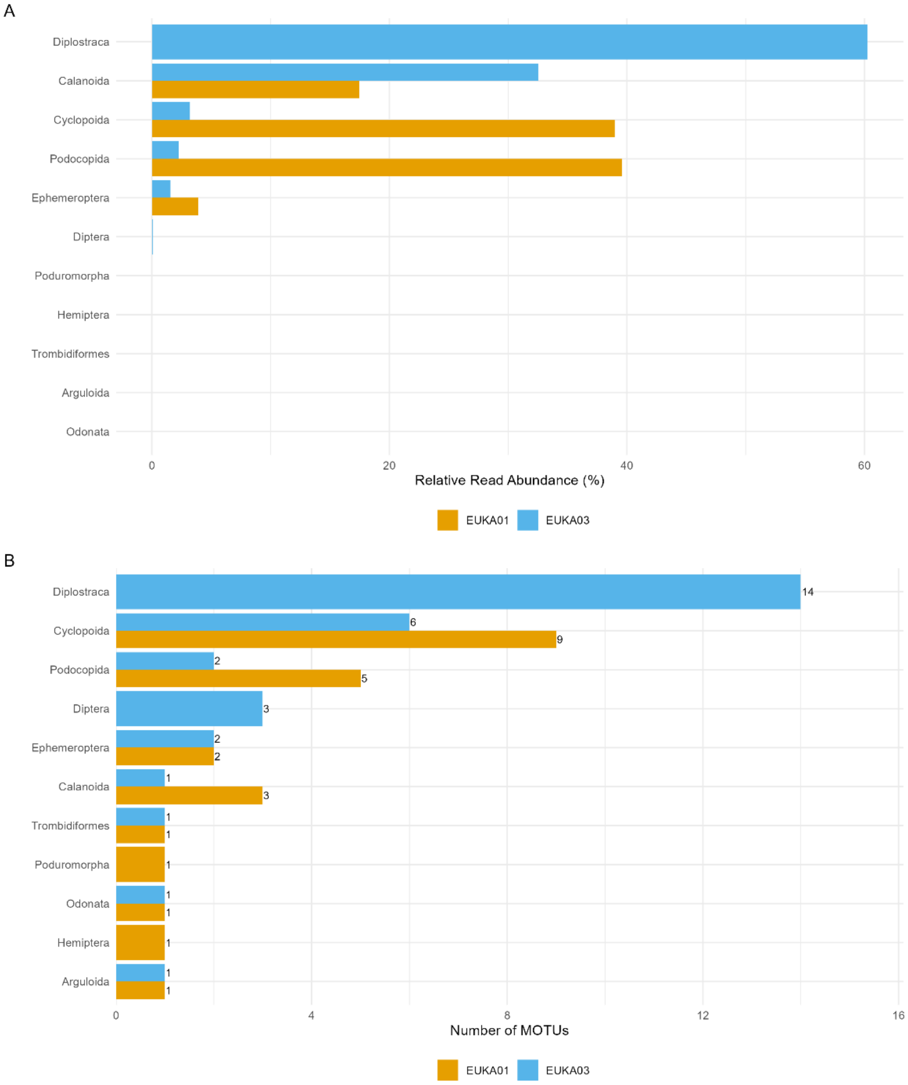

Composition of the phylum Arthropoda detected by eDNA metabarcoding. (A) Relative read abundance (RRA) per arthropod order for each marker. (B) Number of MOTUs per arthropod order for each marker. Arthropods represented 17.0% and 46.5% of the reads assigned to aquatic phyla for EUKA01 and EUKA03, respectively (Fig. S2). Reads were dominated by crustacean zooplankton orders, with differences between markers: Diplostraca (cladocerans) were detected only with EUKA03, which they dominated (≈60% of arthropod reads, 14 MOTUs), whereas Cyclopoida and Podocopida dominated EUKA01 reads (≈40% each). Other arthropod orders, including aquatic insects (Ephemeroptera, Diptera, Odonata, Hemiptera), were represented by few MOTUs (1–3) and a negligible share of reads.

#### Figure S9. Canonical correspondence analysis (CCA) threshold check

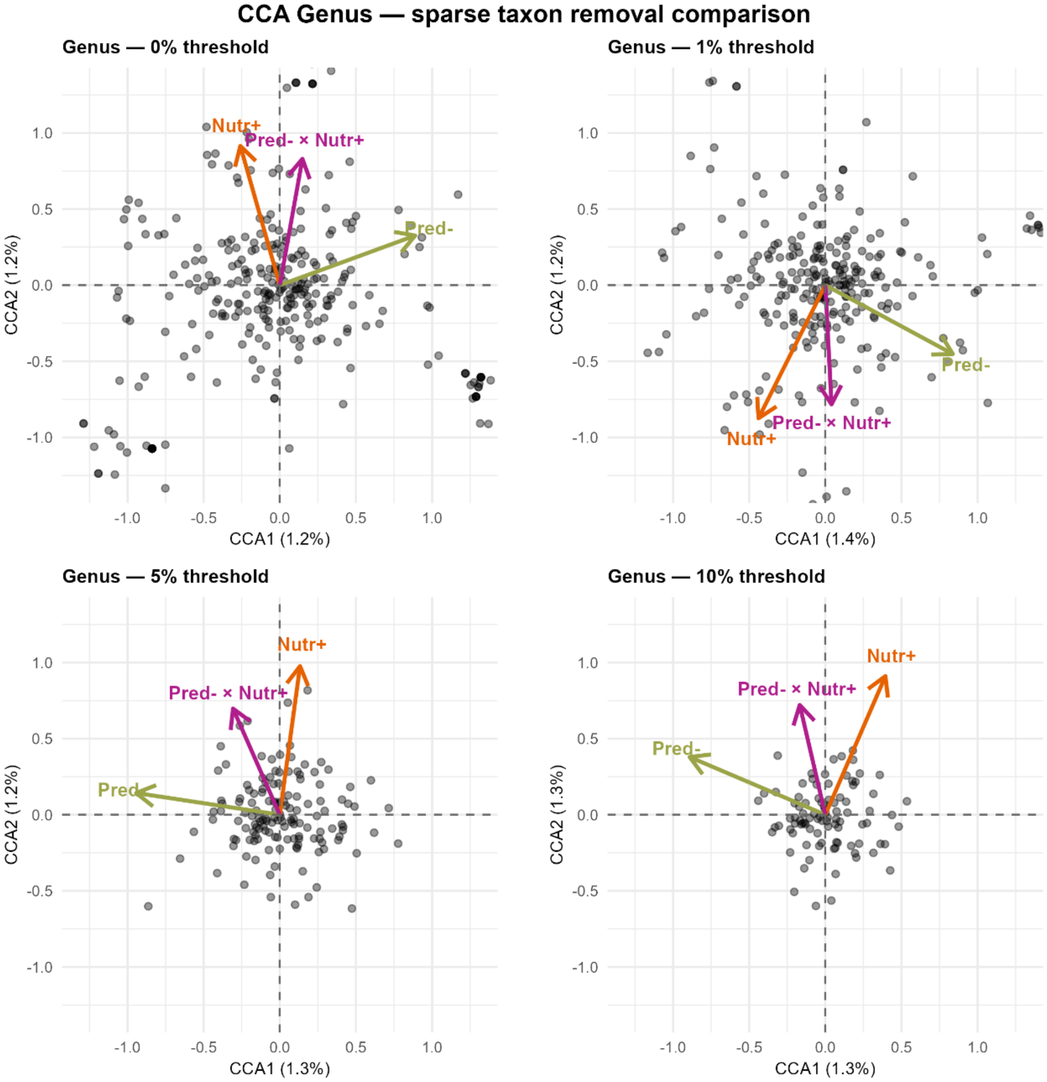

**Canonical correspondence analysis (CCA) threshold check.** CCA biplots of eukaryotic genus composition computed after excluding genera present in 0% (i.e. absent genera only; 311 genera retained), 1% or fewer (251 genera), 5% or fewer (142 genera; main analysis) and 10% or fewer (93 genera) of the 144 samples, corresponding to the twelve months in which all 12 lakes were sampled. Each CCA included predator absence, nutrient addition and their interaction as constraining variables, with collection month as a conditioning variable. Points show the genus scores on the first two constrained axes. Arrows show the biplot scores of predator absence (Pred-, green), nutrient addition (Nutr+, orange) and their interaction (Pred- × Nutr+, magenta). Axis percentages give the proportion of inertia explained by each axis after removal of the variation explained by collection month. The sign of CCA axes is arbitrary, so arrows may point in opposite directions among panels while describing the same structure.

#### Figure S10. Canonical correspondence analysis (CCA) biplot of eukaryotic genera.

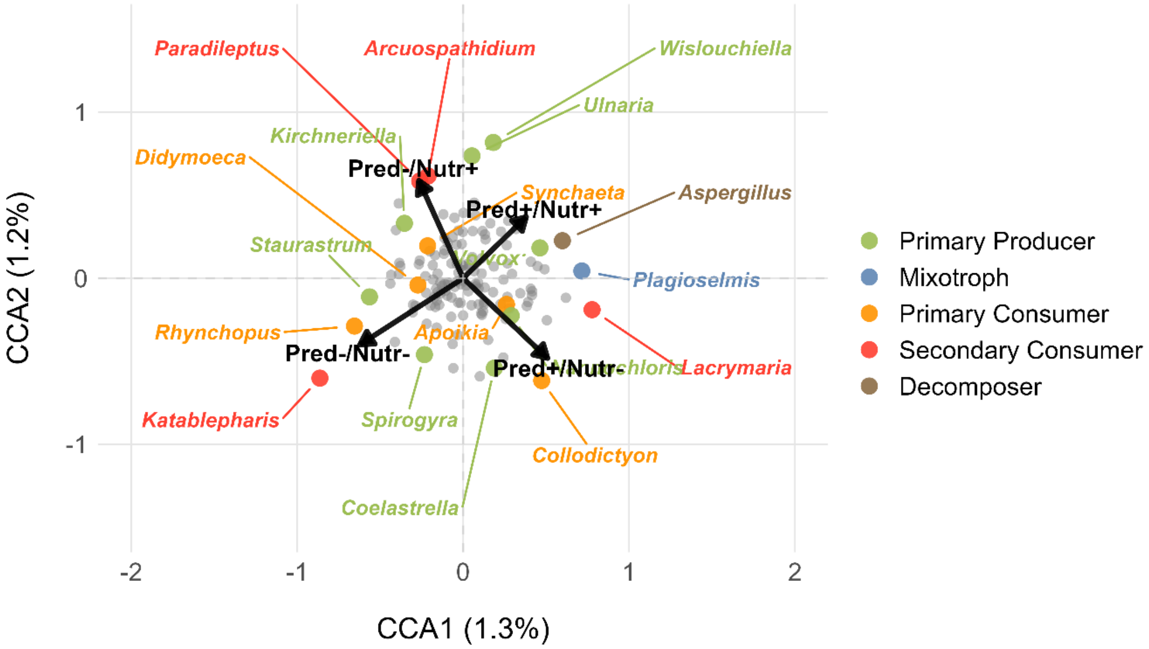

**Canonical correspondence analysis (CCA) biplot of eukaryotic genera.** Points show the scores of the 142 genera present in more than 5% of samples on the first two constrained axes of the CCA including top-predator absence, nutrient addition and their interaction, conditioned on collection month (144 samples). Arrows point to the centroids of the four treatment combinations in the constrained space and were rescaled for display. For each treatment combination, a score was computed for each genus by projecting its position onto the corresponding centroid using all three constrained axes. Genera with the three highest and three lowest scores for at least one treatment combination are highlighted, labelled and coloured by trophic group, as in Fig. 3; all other genera are shown in grey. Because the scores were computed on three axes, the position of a highlighted genus in this two-dimensional projection does not necessarily reflect the strength of its association with a given treatment combination. Axis percentages give the proportion of inertia explained by each axis after removal of the variation explained by collection month.

#### Figure S11. Taxonomic richness across taxonomic levels

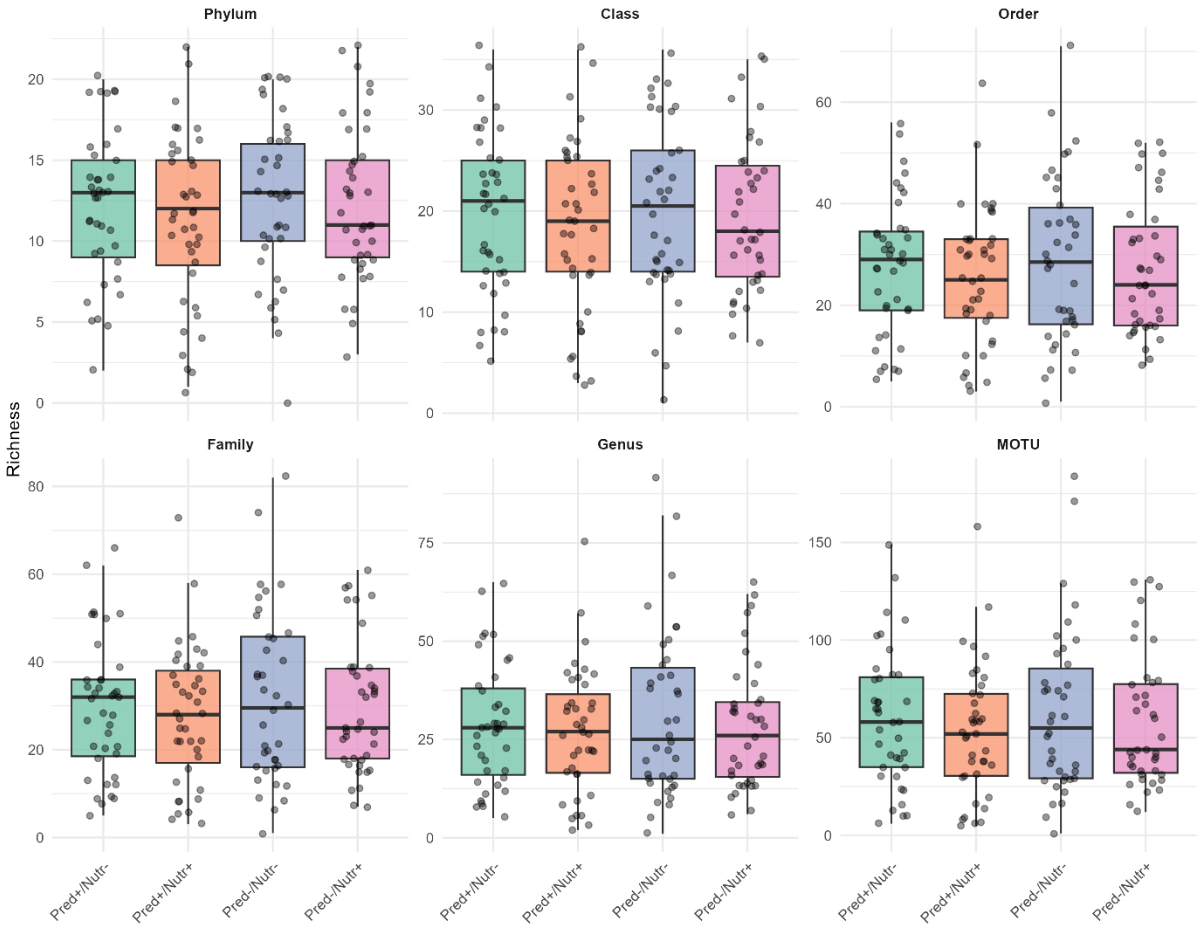

Taxonomic richness (α-diversity) across different taxonomic levels for four experimental treatments. Treatments are: Pred+/Nutr- (predator presence without nutrient addition), Pred-/Nutr- (predator removal without nutrient addition), Pred+/Nutr+ (predator presence with nutrient addition), and Pred-/Nutr+ (predator removal with nutrient addition). Each point represents one monthly sample, with 39 samples per treatment (3 Lakes per treatment × 13 months).

**Figure S12. Fixed-effect estimates from the generalised linear mixed models of taxonomic richness at six taxonomic levels.**

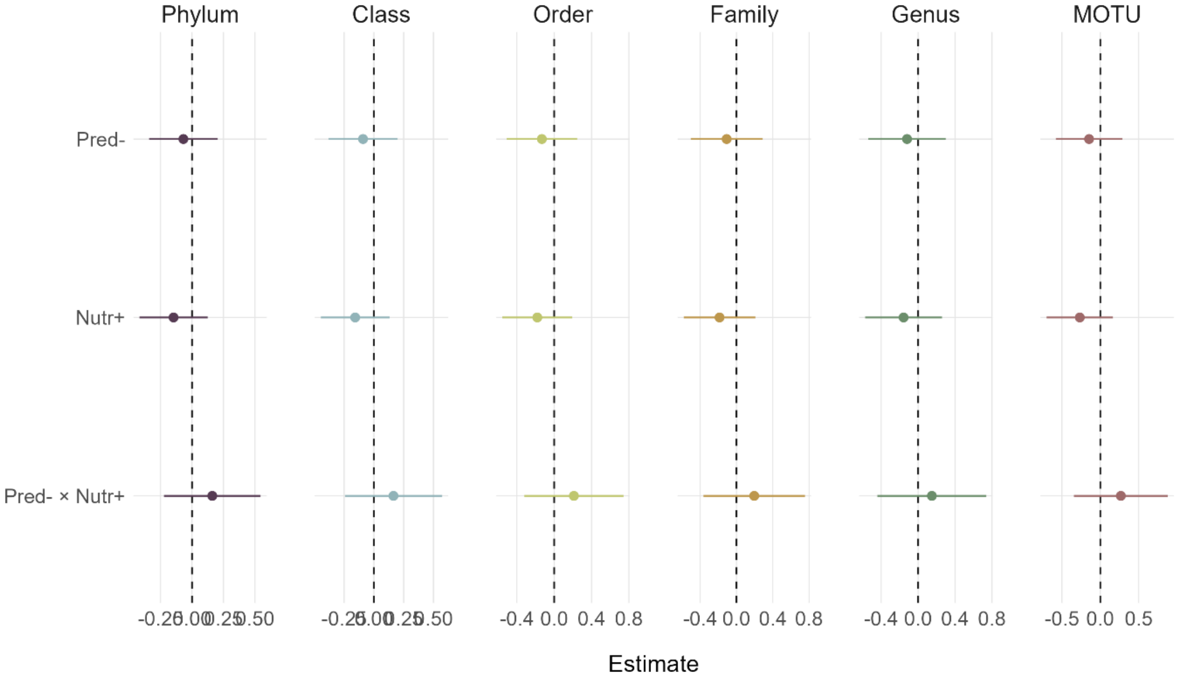

Points show the coefficient estimates on the log scale (Poisson distribution), and bars show 95% Wald confidence intervals (estimate ± 1.96 SE); the dashed vertical line at zero indicates no effect. Coefficients are expressed relative to the reference treatment (top-predators present, no nutrient addition): Pred- is the effect of top-predator absence, Nutr+ is the effect of nutrient addition, and Pred- × Nutr+ is the interaction, i.e. how the nutrient effect differs when predators are absent. All models were fitted on 144 samples from 12 lakes over the 12 fully sampled months and included a random intercept for collection month and a first-order autoregressive structure for each lake.

#### Table S1. Sampling dates and triplicate assignment.

At each sampling. i.e. each month, we perform a triplicate in one of the twelve lakes. To decide the order in which we carry out this control, a random draw using the function ‘sample’ in base R was used (R version 4.0.3. R core Team & R Foundation for Statistical Computing. 2018). Treatments are: Pred+/Nutr- (predator presence without nutrient addition), Pred-/Nutr- (predator removal without nutrient addition), Pred+/Nutr+ (predator presence with nutrient addition), and Pred-/Nutr+ (predator removal with nutrient addition).

| ***Sampling #*** | ***Month*** | ***Date*** | ***Triplicates Lake ID*** | ***Treatment*** |
| --- | --- | --- | --- | --- |
| 1 | April | 21.04.2022 | L10 | Pred+/Nutr- |
| 2 | Mai | 19.05.2022 | L6 | Pred+/Nutr+ |
| 3 | June | 23.06.2022 | L1 | Pred-/Nutr+ |
| 4 | July | 21.07.2022 | L9 | Pred+/Nutr+ |
| 5 | August | 18.08.2022 | L5 | Pred+/Nutr- |
| 6 | September | 20.09.2022 | L11 | Pred-/Nutr+ |
| 7 | October | 21.10.2022 | L2 | Pred-/Nutr- |
| 8 | November | 18.11.2022 | L8 | Pred-/Nutr+ |
| 9 | December | 15.12.2022 | L12 | Pred-/Nutr- |
| 10 | January | 25.01.2023 | L3 | Pred+/Nutr+ |
| 11 | February | 21.02.2023 | L7 | Pred-/Nutr- |
| 12 | March | 28.03.2023 | L4 | Pred+/Nutr- |
| 13 | April | 03.05.2023 | L6 | Pred+/Nutr+ |

**Table S2. Fate of reads and unique sequences across the OBITools bioinformatic processing steps.**

| | **P1** | | | | **P2** | | | | **P3** | | | | **P4** | | | |
|---|---|---|---|---|---|---|---|---|---|---|---|---|---|---|---|---|
| | **Euka01** | | **Euka03** | | **Euka01** | | **Euka03** | | **Euka01** | | **Euka03** | | **Euka01** | | **Euka03** | |
| | #unique sequence | #reads | #unique sequence | #reads | #unique sequence | #reads | #unique sequence | #reads | #unique sequence | #reads | #unique sequence | #reads | #unique sequence | #reads | #unique sequence | #reads |
| 1.obi4_illupairend | 2134217 | 2134217 | 2134217 | 2134217 | 3611007 | 3611007 | 3611007 | 3611007 | 2815971 | 2815971 | 2815971 | 2815971 | 1914227 | 1914227 | 1914227 | 1914227 |
| 2.obi4_rm_unalignedseq | 1852189 | 1852189 | 1852189 | 1852189 | 3429671 | 3429671 | 3429671 | 3429671 | 2635806 | 2635806 | 2635806 | 2635806 | 1492866 | 1492866 | 1492866 | 1492866 |
| 3.obi4_ngsfilter_assigned | 1007897 | 1007897 | 674031 | 674031 | 2002788 | 2002788 | 1095305 | 1095305 | 1532577 | 1532577 | 867630 | 867630 | 802705 | 802705 | 534693 | 534693 |
| 4.obi4_dereplicated_seq | 103517 | 1007897 | 67170 | 674031 | 190186 | 2002788 | 102353 | 1095305 | 134354 | 1532577 | 79007 | 867630 | 86759 | 802705 | 54290 | 534693 |
| 6.obi4_cleanPCR | 103517 | 1007897 | 67170 | 674031 | 190186 | 2002788 | 102353 | 1095305 | 134354 | 1532577 | 79007 | 867630 | 86759 | 802705 | 54290 | 534693 |
| 7.obi4_count10_size | 67484 | 857416 | 43266 | 588556 | 119274 | 1689314 | 62260 | 945588 | 84825 | 1298121 | 49511 | 754936 | 54977 | 692949 | 33848 | 462557 |
| 10.obi4_sumaclust | 1733 | 777308 | 1493 | 534931 | 3266 | 1550950 | 2240 | 868017 | 1898 | 1200955 | 1595 | 695360 | 1547 | 628797 | 1129 | 421516 |
| 11.Taxo_assigned | 1733 | 777308 | 1493 | 534931 | 3266 | 1550950 | 2240 | 868017 | 1898 | 1200955 | 1595 | 695360 | 1547 | 628797 | 1129 | 421516 |
| 12.Taxo_pathadded | 663 | 357868 | 1473 | 533005 | 3084 | 1532620 | 2207 | 866494 | 1153 | 679963 | 201 | 99214 | 895 | 403932 | 1104 | 419824 |
| 13.Obi1_Taxo_pathadded | 663 | 357868 | 1473 | 533005 | 3084 | 1532620 | 2207 | 866494 | 1153 | 679963 | 201 | 99214 | 895 | 403932 | 1104 | 419824 |
| 14.tab | 663 | 357868 | 1473 | 533005 | 3084 | 1532620 | 2207 | 866494 | 1153 | 679963 | 201 | 99214 | 895 | 403932 | 1104 | 419824 |

#### Table S3. MetabaR checks and threshold values.

| | Plate ID | Threshold sequencing depth | Proportion of PCR good seq. depth | Proportion of replicating PCR | Threshold tag jump |
| --- | --- | --- | --- | --- | --- |
| Euka01 | P1_DNA | 100 | 0.944 | 0.994 | 0.010 |
| | P2_DNA | 100 | 0.969 | 0.984 | 0.001 |
| | P3_DNA | 100 | 0.951 | 0.989 | 0.010 |
| | P4_DNA | 100 | 0.887 | 0.984 | 0.010 |
| Euka03 | P1_DNA | 100 | 0.994 | 0.984 | 0.010 |
| | P2_DNA | 100 | 0.975 | 0.995 | 0.030 |
| | P3_DNA | 100 | 0.840 | 0.910 | 0.010 |
| | P4_DNA | 100 | 0.863 | 0.958 | 0.001 |

#### Table S4. Effect of metabaR quality filtering on reads and MOTU richness by sequencing plate and marker.

| Plate | Marker | N PCR replicates | Mean reads pre | Mean reads post | Reads retained | Mean MOTUs pre | Mean MOTUs post | MOTUs retained |
| --- | --- | --- | --- | --- | --- | --- | --- | --- |
| P1 | EUKA01 | 149 | 1,433 | 1,373 | 95.2% | 56 | 46 | 80.9% |
| P1 | EUKA03 | 158 | 2,702 | 2,623 | 97.1% | 124 | 105 | 86.6% |
| P2 | EUKA01 | 141 | 7,120 | 6,465 | 90.8% | 212 | 180 | 84.2% |
| P2 | EUKA03 | 157 | 4,230 | 4,006 | 95.3% | 158 | 112 | 69.9% |
| P3 | EUKA01 | 130 | 2,117 | 1,979 | 93.5% | 107 | 86 | 79.8% |
| P3 | EUKA03 | 131 | 720 | 707 | 98.2% | 22 | 19 | 81.1% |
| P4 | EUKA01 | 148 | 1,758 | 1,640 | 93.3% | 88 | 74 | 83.1% |
| P4 | EUKA03 | 143 | 2,371 | 2,310 | 97.4% | 102 | 91 | 90.1% |
| P5 | EUKA01 | 157 | 3,498 | 3,435 | 98.2% | 163 | 146 | 86.9% |
| P5 | EUKA03 | 158 | 2,565 | 2,514 | 98.0% | 171 | 149 | 88.6% |
| Overall | Both | 1,472 | 2,875 | 2,730 | 95.0% | 122 | 102 | 83.8% |

#### Table S5: Inertia partition of the canonical correspondence analysis (CCA) of eukaryotic genus composition.

The CCA was performed on genus presence/absence data (142 genera present in more than 5% of samples) from 144 samples, corresponding to 12 lakes sampled during the 12 months in which all lakes were sampled. The model included top-predator absence, nutrient addition and their interaction (3 df), with lakes where predators are present and without nutrient addition as the reference, and collection month as a conditioning variable to remove temporal variation prior to fitting the treatment effects. *Inertia* is expressed as scaled chi-square. *Proportions* are given relative to total inertia and relative to the inertia remaining after removal of the variation explained by collection month. Constrained inertia corresponds to the variation explained by the treatments, and unconstrained inertia to the residual variation.

| **CCA inertia partition — Genus (>5% threshold)** | | | |
|---|---:|---:|---:|
| **Component** | **Inertia** | **% total** | **% after month removed** |
| Total | 4.037 | 100.00 | |
| Conditional (collection month) | 0.710 | 17.57 | |
| Constrained (predator × nutrients) | 0.109 | 2.71 | 3.29 |
| Unconstrained (residual) | 3.218 | 79.72 | 96.71 |

n = 144 samples, 142 genera. Collection month included as conditioning variable.

#### Table S6. Eigenvalues of the canonical correspondence analysis (CCA) of eukaryotic genus composition.

Eigenvalues are given for the three constrained axes (CCA1–CCA3) and the first three unconstrained axes (CA1–CA3) of the model including top-predator absence, nutrient addition and their interaction, conditioned on collection month (144 samples, 142 genera present in more than 5% of samples). Each eigenvalue is expressed as a proportion of total inertia and as a proportion of the inertia remaining after removal of the variation explained by collection month; the latter values correspond to the percentages reported on the axes of Fig. 2.

| **CCA eigenvalues — Genus (>5% threshold)** | | | |
| --- | ---: | ---: | ---: |
| **Axis** | **Eigenvalue** | **% total** | **% after month removed** |
| CCA1 | 0.045 | 1.11 | 1.35 |
| CCA2 | 0.040 | 1.00 | 1.21 |
| CCA3 | 0.024 | 0.61 | 0.73 |
| CA1 | 0.151 | 3.74 | 4.54 |
| CA2 | 0.126 | 3.12 | 3.79 |
| CA3 | 0.109 | 2.69 | 3.27 |

CCA: constrained axes; CA: first unconstrained axes.

#### Table S7: Permutational analysis of variance (PERMANOVA) on the canonical correspondence analysis (CCA) of eukaryotic genus composition.

The overall test assesses differences among the four treatment combinations in the model including predator absence, nutrient addition and their interaction, with lakes where predators are present and without nutrient addition as the reference. The main effects of predator absence and nutrient addition were assessed by marginal tests in the additive model (residual df = 130), and their interaction by a marginal test in the full model; the residual row corresponds to the full model (df = 129). All models were conditioned on collection month. Inertia is the scaled chi-square variation attributed to each term and F is the pseudo-F statistic. P-values were obtained from 999 permutations of whole lakes, preserving the temporal sequence of samples within each lake. Significance codes: *** $p \leq 0.001$, ** $p \leq 0.01$, * $p \leq 0.05$, . $p \leq 0.1$; p-values below 0.05 are shown in bold.

| **PERMANOVA on the CCA — Genus (>5% threshold)** | | | | | |
| --- | --- | ---: | ---: | ---: | --- |
| **Threshold** | **Effect** | **df** | **Inertia** | **F value** | **p-value** |
| >5% | Overall (4 treatments) | 3 | 0.109 | 1.462 | 0.256 |
| >5% | Pred- | 1 | 0.043 | 1.740 | 0.064 . |
| >5% | Nutr+ | 1 | 0.040 | 1.607 | 0.141 |
| >5% | Pred- × Nutr+ | 1 | 0.026 | 1.037 | 0.983 |
| >5% | Residual | 129 | 3.218 | | |

#### Table S8. Scores and trophic groups of the 19 eukaryotic genera most strongly associated with each treatment combination.

Scores were derived from the canonical correspondence analysis (CCA) of genus presence/absence data, including top-predator absence, nutrient addition and their interaction, conditioned on collection month (144 samples, 142 genera present in more than 5% of samples; Tables S5–S7). For each treatment combination, the score of a genus is the projection of its position onto the centroid of that treatment combination in the space of the three constrained axes. Positive scores indicate a positive association and negative scores a negative association with the treatment combination. For each treatment combination, the three genera with the highest and the three with the lowest scores were selected, yielding 19 genera; scores in bold indicate the treatment combination(s) for which each genus was selected. Trophic groups were assigned from AquaticWeb database. Pred+ and Pred-: lakes with and without top-predators; Nutr- and Nutr+: lakes without and with nutrient addition.

| Genus | Trophic group | Pred+/Nutr- | Pred+/Nutr+ | Pred-/Nutr- | Pred-/Nutr+ |
| --- | --- | ---: | ---: | ---: | ---: |
| *Apoikia* | Primary consumer | 0.03 | 0.80 | 0.09 | **-0.96** |
| *Arcuospathidium* | Secondary consumer | -0.40 | -0.47 | -0.58 | **1.58** |
| *Aspergillus* | Decomposer | 0.41 | 0.70 | **-0.99** | -0.08 |
| *Coelastrella* | Primary producer | 0.81 | -0.35 | 0.19 | **-0.74** |
| *Collodictyon* | Primary consumer | **1.32** | -0.36 | -0.21 | **-0.84** |
| *Didymoeca* | Primary consumer | 0.06 | **-0.79** | 0.18 | 0.56 |
| *Katablepharis* | Secondary consumer | -0.59 | -0.75 | **1.87** | -0.65 |
| *Kirchneriella* | Primary producer | **-0.95** | 0.33 | 0.34 | 0.33 |
| *Lacrymaria* | Secondary consumer | **1.07** | 0.46 | -0.90 | -0.66 |
| *Nannochloris* | Primary producer | **0.87** | -0.47 | -0.42 | -0.00 |
| *Paradileptus* | Secondary consumer | -0.83 | 0.14 | -0.20 | **1.00** |
| *Plagioselmis* | Mixotroph | 0.79 | 0.55 | **-1.03** | -0.30 |
| *Rhynchopus* | Primary consumer | -0.34 | **-0.91** | **1.07** | 0.13 |
| *Spirogyra* | Primary producer | 0.50 | **-1.02** | 0.52 | -0.06 |
| *Staurastrum* | Primary producer | -0.75 | -0.15 | **1.03** | -0.17 |
| *Synchaeta* | Primary consumer | **-0.96** | **0.84** | 0.48 | -0.36 |
| *Ulnaria* | Primary producer | -0.44 | 0.18 | **-0.90** | **1.29** |
| *Volvox* | Primary producer | -0.11 | **1.25** | -0.48 | -0.64 |
| *Wislouchiella* | Primary producer | **-0.94** | **1.28** | -0.75 | 0.53 |

#### Table S9. Fixed effects of the generalized linear mixed model (GLMM) of within-treatment community heterogeneity.

Heterogeneity was measured as Sørensen dissimilarity (presence–absence) between pairs of lakes sharing the same treatment combination, computed each month. The data were the 142 genera detected in more than 5% of samples. The analysis used the 12 months in which all 12 lakes were sampled, giving 144 values: 12 lake pairs (3 per treatment) × 12 months. Dissimilarity was modelled with a beta distribution (logit link), with top-predator absence, nutrient addition and their interaction as fixed effects. Collection month was included as a random intercept to account for variation shared by all lakes in a given month. A first-order autoregressive (AR1) structure across months within each lake pair accounted for temporal autocorrelation between repeated measures of the same pair. Estimates are on the logit scale and are given relative to the reference treatment (Pred+/Nutr−). CI = 95% Wald confidence intervals; $p$-values are from Wald $z$ tests. Significance codes: *** $p < 0.001$, ** $p < 0.01$, * $p < 0.05$, . $p < 0.1$.

**GLMM fixed effects — Sørensen dissimilarity (genus, >5%)**

| Term | Estimate | Std. Error | z value | Lower CI | Upper CI | p-value |
|---|---:|---:|---:|---:|---:|---|
| Intercept (Pred+, no nutrients) | 0.665 | 0.161 | 4.124 | 0.349 | 0.982 | **0.000 ***** |
| Pred- (without nutrients) | -0.033 | 0.216 | -0.154 | -0.456 | 0.389 | 0.878 |
| Nutr+ (with predators) | 0.009 | 0.213 | 0.041 | -0.409 | 0.426 | 0.967 |
| Pred- × Nutr+ | 0.045 | 0.304 | 0.147 | -0.551 | 0.640 | 0.883 |

Estimates on the logit scale (beta family).

#### Table S10. Type II Wald $\chi^2$ tests for the fixed effects of the generalized linear mixed model (GLMM) of within-treatment community heterogeneity.

The model tested the effects of predator absence, nutrient addition and their interaction on Sørensen dissimilarity between lakes sharing the same treatment combination, computed each month. Dissimilarity was calculated from presence–absence data of the 142 genera detected in more than 5% of samples. The analysis used the 12 months in which all 12 lakes were sampled, giving 144 values: 12 lake pairs × 12 months. Dissimilarity was modelled with a beta distribution (logit link). Collection month was included as a random intercept, and a first-order autoregressive (AR1) structure across months within each lake pair accounted for repeated measures. Df = degrees of freedom. Significance codes: *** $p < 0.001$, ** $p < 0.01$, * $p < 0.05$, . $p < 0.1$.

| **Type II Wald $\chi^2$ tests — Sørensen dissimilarity (genus, >5%)** | | | |
| --- | ---: | ---: | --- |
| **Effect** | **Chi-square** | **Df** | **p-value** |
| Pred- | 0.005 | 1 | 0.945 |
| Nutr+ | 0.042 | 1 | 0.838 |
| Pred- × Nutr+ | 0.022 | 1 | 0.883 |

#### Table S11. Fixed-effect estimates from the generalised linear mixed models (GLMMs) of taxonomic richness (α-diversity) at six taxonomic levels (n = 144 samples from 12 lakes over the 12 fully sampled months).

Models were fitted with a Poisson distribution (log link) and included a random intercept for collection month and a first-order autoregressive structure for each lake, to account for seasonal variation shared among lakes and for repeated sampling of each lake. Estimates are on the log scale and are expressed relative to the reference treatment (Pred+/Nutr-: top-predators present, no nutrient addition): Pred- is the effect of top-predator absence without nutrient addition, Nutr+ is the effect of nutrient addition with predators present, and Pred- × Nutr+ is the interaction. The table gives standard errors, z values, 95% Wald confidence intervals (estimate ± 1.96 SE) and p-values from Wald z-tests. Tests of each term are given in Table S11 (Type II Wald $\chi^2$ tests). Significance levels: *** $p < 0.001$, ** $p < 0.01$, * $p < 0.05$.

**Table S11. Fixed effects from GLMMs analysing α-diversity across taxonomic levels.**

| Taxonomic Level | Term | Estimate | Std. Error | z value | Lower 95% CI | Upper 95% CI | p-value |
| --- | --- | ---: | ---: | ---: | ---: | ---: | --- |
| Phylum | Intercept | 2.534 | 0.101 | 25.206 | 2.337 | 2.731 | **0.000** *** |
| | Pred- | -0.068 | 0.139 | -0.491 | -0.341 | 0.204 | 0.623 |
| | Nutr+ | -0.147 | 0.138 | -1.062 | -0.417 | 0.124 | 0.288 |
| | Pred- × Nutr+ | 0.161 | 0.196 | 0.822 | -0.223 | 0.545 | 0.411 |
| Class | Intercept | 2.989 | 0.109 | 27.340 | 2.775 | 3.204 | **0.000** *** |
| | Pred- | -0.091 | 0.148 | -0.618 | -0.381 | 0.198 | 0.537 |
| | Nutr+ | -0.157 | 0.147 | -1.072 | -0.445 | 0.130 | 0.284 |
| | Pred- × Nutr+ | 0.164 | 0.208 | 0.788 | -0.244 | 0.573 | 0.431 |
| Order | Intercept | 3.297 | 0.141 | 23.462 | 3.021 | 3.572 | **0.000** *** |
| | Pred- | -0.132 | 0.192 | -0.687 | -0.509 | 0.245 | 0.492 |
| | Nutr+ | -0.181 | 0.191 | -0.946 | -0.555 | 0.194 | 0.344 |
| | Pred- × Nutr+ | 0.211 | 0.271 | 0.778 | -0.320 | 0.742 | 0.437 |
| Family | Intercept | 3.359 | 0.148 | 22.634 | 3.068 | 3.650 | **0.000** *** |
| | Pred- | -0.108 | 0.202 | -0.535 | -0.504 | 0.288 | 0.593 |
| | Nutr+ | -0.186 | 0.201 | -0.927 | -0.580 | 0.208 | 0.354 |
| | Pred- × Nutr+ | 0.196 | 0.285 | 0.687 | -0.363 | 0.754 | 0.492 |

**Table S11. Fixed effects from GLMMs analysing α-diversity across taxonomic levels.**

| Taxonomic Level | Term | Estimate | Std. Error | z value | Lower 95% CI | Upper 95% CI | p-value |
|---|---|---|---|---|---|---|---|
| Genus | Intercept | 3.319 | 0.158 | 20.951 | 3.008 | 3.629 | **0.000 ***** |
| | Pred- | -0.120 | 0.214 | -0.561 | -0.538 | 0.299 | 0.575 |
| | Nutr+ | -0.157 | 0.212 | -0.741 | -0.573 | 0.259 | 0.459 |
| | Pred- × Nutr+ | 0.149 | 0.301 | 0.495 | -0.441 | 0.739 | 0.620 |
| MOTUs | Intercept | 4.034 | 0.165 | 24.522 | 3.712 | 4.357 | **0.000 ***** |
| | Pred- | -0.146 | 0.221 | -0.660 | -0.579 | 0.288 | 0.510 |
| | Nutr+ | -0.267 | 0.221 | -1.210 | -0.699 | 0.165 | 0.226 |
| | Pred- × Nutr+ | 0.268 | 0.312 | 0.860 | -0.343 | 0.880 | 0.390 |

#### Table S12. Type II Wald $\chi^2$ tests of the fixed effects in the generalized linear mixed models (GLMMs) of taxonomic richness (α-diversity) at six taxonomic levels (n = 144 samples from 12 lakes over 12 month).

Models were fitted with a Poisson distribution (log link) and included a random intercept for collection month and a first-order autoregressive structure for each lake; coefficient estimates are given in Table S10. Type II tests assess each main effect after accounting for the other main effect, and the interaction after both main effects. Significance levels: *** $p < 0.001$, ** $p < 0.01$, * $p < 0.05$.

**Table S11. Type II Wald $\chi^2$ tests from GLMMs analysing taxonomic richness (α-diversity) across taxonomic levels.[a]**

| Taxonomic Level | Effect | Chi-square | Df | p-value |
|---|---|---:|---:|---|
| Phylum | Pred- | 0.017 | 1 | 0.897 |
| | Nutr+ | 0.461 | 1 | 0.497 |
| | Pred- × Nutr+ | 0.676 | 1 | 0.411 |
| Class | Pred- | 0.007 | 1 | 0.933 |
| | Nutr+ | 0.529 | 1 | 0.467 |
| | Pred- × Nutr+ | 0.621 | 1 | 0.431 |
| Order | Pred- | 0.037 | 1 | 0.847 |
| | Nutr+ | 0.314 | 1 | 0.575 |
| | Pred- × Nutr+ | 0.605 | 1 | 0.437 |
| Family | Pred- | 0.005 | 1 | 0.946 |
| | Nutr+ | 0.389 | 1 | 0.533 |
| | Pred- × Nutr+ | 0.472 | 1 | 0.492 |
| Genus | Pred- | 0.089 | 1 | 0.766 |
| | Nutr+ | 0.305 | 1 | 0.581 |
| | Pred- × Nutr+ | 0.245 | 1 | 0.620 |
| MOTUs | Pred- | 0.005 | 1 | 0.942 |
| | Nutr+ | 0.725 | 1 | 0.395 |
| | Pred- × Nutr+ | 0.739 | 1 | 0.390 |
